# Targeting pro-inflammatory tissue-infiltrating T lymphocytes restores alveolar type 2 cells in the aging lung

**DOI:** 10.64898/2026.12.25.776652

**Authors:** Agnieszka A. Wendorff, Jordan Brown, Alexander L. Li, Qijing Xie, Joy A. Pai, Tsotne Chitiashvili, Kayley Hake, Evangelia Malahias, Ka Man Li, Tuan Andrew Nguyen, David G. Hendrickson, Cynthia Kenyon, Astrid Gillich

## Abstract

Alveolar type 2 (AT2) epithelial cells maintain pulmonary homeostasis and serve as progenitors for alveolar repair but undergo exhaustion and depletion with age. While chronic low-grade inflammation (“inflammaging”) accompanies aging, how age-associated immune remodeling drives AT2 dysfunction remains unclear. Using whole-mount 3D imaging and single-cell RNA-sequencing with *in vivo* intravascular immune labeling, we show that aged mouse lungs develop prominent tertiary lymphoid structure (TLS)-like aggregates and accumulate clonally expanded Th1, Th17 and Tfh CD4 lymphocytes alongside interferon-gamma (IFNγ)-producing granzyme K (*Gzmk*^+^) CD8 T cells. These tissue-resident lymphocytes establish direct contact and communication with AT2 cells, which exhibit hyperactivated IFNγ signaling, suppressed WNT/β-catenin signaling, and reduced cell numbers. Depletion of either CD4 or CD8 T cells in aged mice attenuates alveolar epithelial interferon signatures, reverses age-associated transcriptional dysregulation and restores AT2 cell numbers. Furthermore, pharmacologic blockade of lymphotoxin-beta (LTβR) signaling reduces T cell infiltration, attenuates interferon and stress responses, and restores WNT/β-catenin signaling in aged AT2 cells. Targeting immune-epithelial crosstalk thus emerges as a therapeutic strategy to restore alveolar progenitors and counteract age-related pulmonary decline.

## Introduction

Aging drives progressive structural and functional decline in the lung, characterized by impaired gas exchange and a compromised regenerative response to injury^1,2^. During homeostasis, the respiratory surface is maintained by alveolar type 2 (AT2) epithelial cells, which secrete pulmonary surfactant to prevent alveolar collapse. Upon injury, AT2 cells also function as facultative progenitors that self-renew and differentiate into squamous alveolar type 1 (AT1) cells to restore the alveolar epithelium^3,4^. However, with advancing age, AT2 cells accumulate epigenetic, transcriptomic, and metabolic alterations that impair self-renewal and induce progenitor exhaustion, ultimately resulting in depletion of the AT2 pool^5–7^. Although impaired alveolar epithelial repair is increasingly recognized as a key underlying cause of age-associated respiratory pathologies and chronic lung diseases, including idiopathic pulmonary fibrosis (IPF) and chronic obstructive pulmonary disease (COPD)^8–10^, the local environmental signals and mechanisms that initiate and sustain AT2 progenitor decline remain poorly defined^11^.

Because the alveolar epithelium forms the body’s largest mucosal interface with the external environment, it requires continuous immunosurveillance to clear inhaled pathogens and damaged or infected cells without compromising respiratory function^12,13^. Chronological aging disrupts this balance through profound remodeling of both the innate and adaptive immune system, a process termed “immunosenescence”^14,15^. For example, aging impairs alveolar macrophage phagocytosis, disrupts natural killer (NK) cell responses, and diminishes antigen processing and presentation by professional antigen presenting cells (APCs)^16–19^. Furthermore, thymic involution reduces naïve T lymphocyte output, resulting in constriction of the peripheral T-cell receptor (TCR)-repertoire and diminished responses to novel antigens^20–22^. Collectively, these features of immunosenescence may impair durable protective immunity at the pulmonary barrier, increasing susceptibility to respiratory infections, delaying recovery, reducing vaccine efficacy, and elevating infection-related mortality in older adults^12,23,24^.

Recent advances in single-cell transcriptomics have provided unprecedented insights into how aging alters the cellular and transcriptional landscape of non-lymphoid organs, including the lung^25–27^. Alongside systemic immune aging and functional decline, the aged lung parenchyma exhibits signs of chronic, low-grade inflammation, collectively called “inflammaging”^28,29^. While existing single-cell aging atlases have cataloged pulmonary cell states and age-associated transcriptional changes, they remain limited in their ability to accurately resolve and quantify extravasated lung-infiltrating immune cells. As a result, the composition of bona fide aged lung-resident immune cells remains unclear, as is their topographical position in relation to AT2 cells. Consequently, the specific identity of aged immune cells positioned to most significantly impact AT2 progenitors - via either proximal paracrine signaling or establishment of direct intercellular contact - and what the effects are of this interaction remain poorly understood. Finally, whether disruption of these immune-AT2 cell communication axes could have the potential to restore alveolar epithelial homeostasis, remains largely unexplored.

Here, we combine single-cell RNA-sequencing with *in vivo* intravascular immune labeling and immunophenotypic profiling of the aging mouse lung to distinguish true parenchymal immune cell infiltration and resolve its impact on the alveolar epithelium. Our findings identify tissue-infiltrating T lymphocytes as actionable upstream drivers of alveolar epithelial progenitor decline, highlighting T cell-epithelial crosstalk as a putative therapeutic target to restore AT2 homeostasis in the aging lung.

## Results

### The aging lung features extensive immune-cell infiltration and aggregate formation reminiscent of compositionally complex tertiary lymphoid structures

Persistent low-grade inflammation has been identified as a key underlying cause of age-related functional tissue failure and compromised repair across multiple organs^30–32^. To understand how age-associated inflammation impacts the pulmonary microenvironment, we combined state-of-the-art techniques to comprehensively characterize the transcriptional, topographical, and immunophenotypic landscapes of the aging murine lung.

Immunostaining and 3-dimensional light sheet imaging of whole lung lobes from healthy young (4-month-old) and aged (20-month-old) mice revealed consistent, though quantitatively variable, immune-rich foci exclusively in the lungs of aged animals (Fig. 1a; Extended Data Fig. 1). Immune aggregates were associated with pulmonary airways, arteries and veins, and were also present throughout the alveolar regions of aged lungs, with evidence of spatial organization into follicular dendritic cell-(FDC) and B cell-rich (CD21/35^+^) cores surrounded by T-cell (CD3^+^) zones (Fig. 1a; Extended Data Fig. 1). In addition to dominant B and T lymphocytes, single-molecule RNA fluorescence *in situ* hybridization (smFISH) further identified considerable cellular diversity within aggregates, with an intermingling of classical type 1 (*Xcr1*) and type 2 (*Cd209a*) dendritic cells, plasmacytoid (*Siglech*) and migratory (*Cacnb3*) dendritic cells, interstitial macrophages (*C1qa*), NK cells (*Ncr1*) and plasma cells (*Tnfrsf17*) (Extended Data Fig. 2). Immune foci also contained M1-like interstitial macrophages expressing *Cxcl13*, a key homeostatic chemokine that guides T follicular helper (Tfh) and B-cell migration and supports the formation of ectopic lymphoid structures at sites of inflammation^33–36^, as well as endothelial cells expressing *Ccl19*, responsible for trafficking of T, B and dendritic cells to secondary lymphoid organs^37–39^ (Extended Data Fig. 2e, g). Furthermore, immune aggregates demonstrated integration with the circulatory system via high endothelial venules (HEVs) and lymphatics (*Mmrn1*) expressing *Ccl21*, which recruits T cells and dendritic cells to secondary lymphoid organs and supports adaptive immune responses^40–43^ (Extended Data Fig. 2e, g). Finally, immune foci were enriched in lymphotoxin-β (*Ltb*)-expressing cells intercalated between lymphotoxin-β receptor-positive stroma (Extended Data Fig. 2h-i), consistent with this pathway being the primary molecular driver of lymphoid neogenesis^44,45^. Taken together, age-associated immune aggregates are compositionally and organizationally highly reminiscent of tertiary lymphoid structures (TLSs), otherwise known as inducible bronchus-associated lymphoid tissue (iBALT) in the lung^33,46,47^.

**Figure 1.**
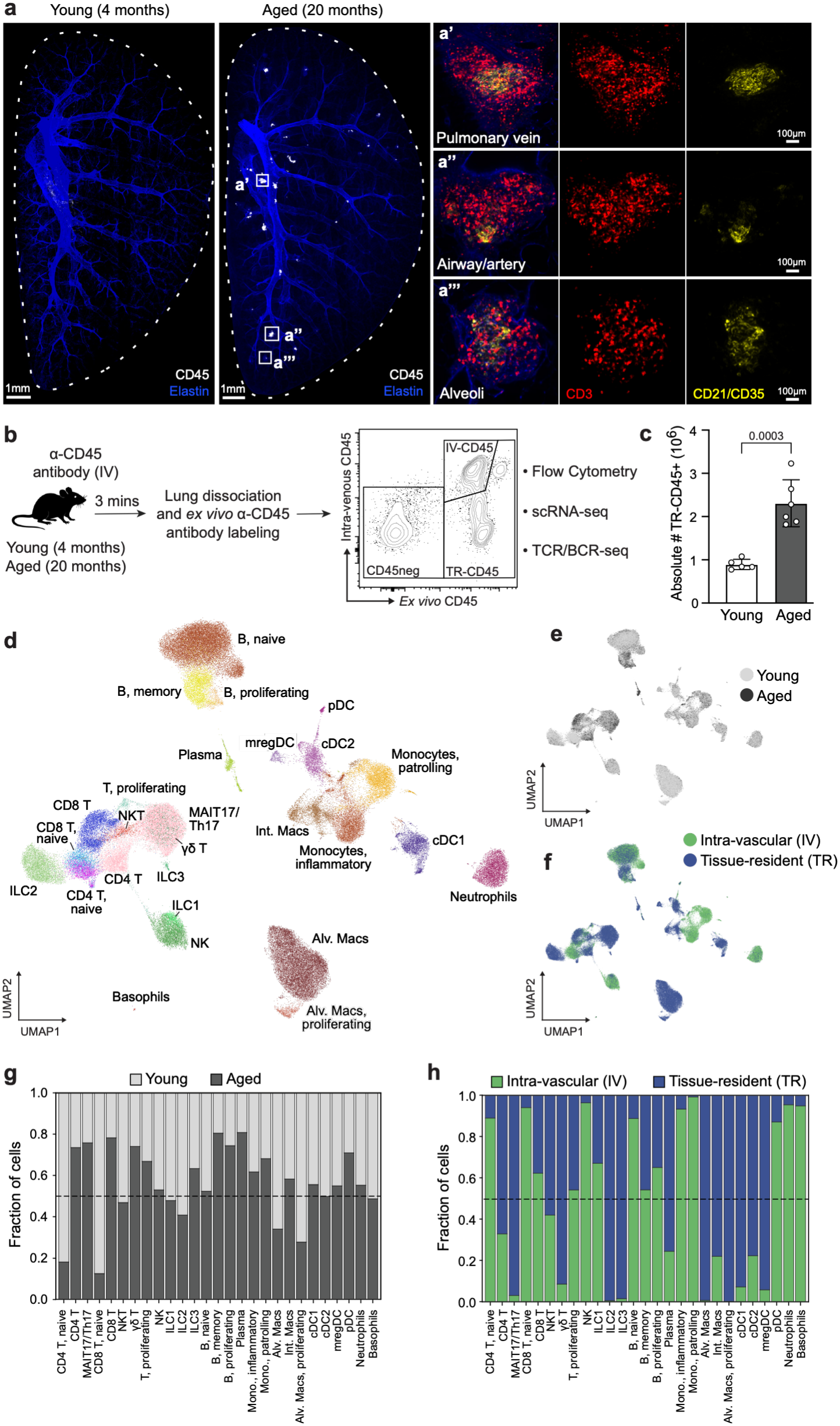
Homeostatic aging drives accumulation of lung-resident immune cells organized into aggregates resembling tertiary lymphoid structures (TLS). **(a)** Whole-mount immunostaining of lung lobes from young (4 months) and aged (20 months) mice, stained for CD45 (white) and elastin (blue). The dashed outline depicts the lobe boundary. Boxed regions on the aged lobe are magnified in **a′–a‴**. **(a′–a‴)** Immune aggregates at three anatomical sites in the aged lung: **(a′)** pulmonary vein, **(a″)** airway/artery, and **(a‴)** alveoli, shown as merged images (left) and as separate CD3 T cells (red) and CD21/CD35 B cells/follicular dendritic cells (yellow) channels. Representative images derived from of *n* = 10 aged mice. Also see **Extended Data Fig. 1** and 2. **(b)** Experimental design. Young (4 months) and aged (20 months) mice received an intravenous anti-CD45 antibody 3 min before euthanasia to label the intravascular compartment. Lungs were then dissociated and labelled *ex vivo* with a second anti-CD45 antibody, resolving three populations: CD45⁻ (neg), intravascular CD45⁺ (IV-CD45) and tissue-resident CD45⁺ (TR-CD45). **(c)** Absolute number of TR-CD45⁺ cells per lung in young (*n* = 5) and aged animals (*n* = 6), as in (**b**). Each symbol is one mouse; the bar is mean ± s.d. *P* = Student’s *t*-test, unpaired, two-tailed. **(d)** UMAP embedding and annotation of total lung CD45⁺ immune cells (89,192 cells). *n* = 4 animals per age group. **(e,f)** The same embedding coloured by **(e)** age (young, light grey; aged, dark grey), and **(f)** compartment (intravascular (IV), green; tissue-resident (TR), blue). **(g)** Fraction of each immune population derived from young (light grey) versus aged (dark grey) mice. **(h)** Fraction of each immune population derived from the intravascular (green) versus tissue-resident (blue) compartment.

TLS formation is well documented in the context of tumor immunity, including lung adenocarcinoma^48–50^. Nonetheless, their contribution to lung homeostasis and function during aging, and age-associated progressive and inflammatory lung conditions, such as pulmonary fibrosis (IPF/ILD)^51,52^ and chronic obstructive pulmonary disease (COPD)^53–55^ is much less well understood.

### Single-cell profiling reveals local compositional remodeling of lung-resident immune cells and T-lymphocyte accumulation with age

To elucidate the consequences of chronological aging on the composition of the pulmonary immune landscape, we combined immunophenotypic flow cytometry with single-cell RNA-sequencing (scRNA-seq) of young and aged murine lungs. To distinguish immune cells within the lung microvasculature from those residing in the lung parenchyma, we implemented *in vivo* anti-CD45 antibody labeling followed by flow cytometry separation of intravascular (IV-CD45^+^), tissue-resident (TR-CD45^+^) and non-immune (CD45^−^) compartments in enzymatically dissociated single-cell suspensions of young and aged murine lungs (Fig. 1b). Using this approach, we quantified up to 2.5 million TR-CD45^+^ immune cells in aged lungs; notably, despite the observed absence of immune aggregates, young lungs harbored nearly 1 million TR-CD45^+^ cells (Fig. 1c). Flow cytometry profiling further revealed distinct compositional differences based on age and location (Extended Data Fig. 3a-b). The aged IV-CD45^+^ fraction showed increased representation of pro-inflammatory monocytes (Ly6C^+^) and neutrophils (Ly6G^+^), while the TR-CD45^+^ compartment was enriched in B cells and αβ T lymphocytes, with a corresponding reduction in alveolar macrophages^56^ (Extended Data Fig. 3a-b). In addition to reduced absolute cell numbers, alveolar macrophages in aged lungs exhibited lower F4/80 surface expression, suggestive of altered identity and phagocytic capacity, consistent with reported replenishment by bone marrow-derived monocyte/macrophages (Mo/Mφ). This also coincided with increased surface expression of MHC-I/II, indicating a pro-inflammatory shift in macrophage polarization/function^57–59^ (Extended Data Fig. 3c-d).

To better characterize the transcriptional programs underlying these age- and location-associated changes, we performed scRNA-seq on sorted IV-CD45^+^ and TR-CD45^+^ immune cells (Fig. 1b, d-h). This approach identified 27 transcriptionally distinct clusters representing diverse immune-cell lineages and differentiation states, with minimal homeostatic proliferation (Fig. 1d; Extended Data Fig. 3f-i). Chronological aging correlated with profound remodeling of the pulmonary immune landscape, characterized by reduction of naive T cells and a corresponding expansion of mature effector T-cell subsets, accumulation of γδ T cells, and increased representation of memory B cells and plasma cells (Fig. 1d-h). Anatomical separation further distinguished predominantly intravascular populations - including neutrophils, monocytes and NK cells - from tissue-resident populations composed of classical pulmonary immune lineages, such as interstitial and alveolar macrophages, dendritic cells and innate lymphoid cells (ILC1–3). The TR-CD45 compartment was additionally enriched in plasma cells, CD4 and CD8 effector T lymphocytes, and mucosal-associated invariant T (MAIT) cells (Fig. 1d-h; Extended Data Fig. 3a-b).

Collectively, these findings establish a highly compartmentalized pulmonary immune landscape that undergoes substantial expansion and compositional remodeling, which only partially mirrors systemic immune aging, potentially compromising lung homeostasis and repair capacity. To assess the consequences of these tissue-specific age-associated immune changes, we examined their impact on the transcriptional state of the cellular components of the gas-exchange surface.

### The aging lung microenvironment is characterized by upregulation of inflammatory signatures, accumulation of IFNγ-secreting T lymphocytes and a reduction in AT2 progenitor cell numbers

To understand the impact of aged immune-cell infiltration on alveolar epithelial (AT2) progenitor cells which maintain and repair the gas-exchange surface of the lung, we simultaneously performed scRNA-seq of the non-immune (CD45^−^) fraction isolated from young and aged mice (Fig. 1b). Consistent with previous reports, we identified 15 distinct cell types^26,60–62^ (Fig. 2a; Extended Data Fig. 4a-b, d). Despite minimal relative shifts in cellular composition, we observed distinct cell-type specific transcriptional changes (Fig. 2b; Extended Data Fig. 4c). The transcriptome of aged AT2 cells was dominated by upregulation of Type II interferon (IFNγ) and, to a lesser extent, Type I (IFNα) signaling, suggestive of chronic age-driven inflammation with the potential to impact cell behavior or function^63–65^ (Fig. 2b). In addition, upregulation of IFNγ signaling characterized aged mesothelial cells, adventitial and alveolar fibroblasts, and lymphatic cells (Fig. 2b), which we validated by bulk RNA-seq analysis of AT2 cells, endothelial cells and fibroblasts sorted from young and aged animals (Fig. 2d; Extended Data Fig. 4e-g). As a contributing factor to local inflammation, we identified active immune-cell recruitment into the lung parenchyma based on expression of chemoattractant chemokines: *Cxcl12* (arteries), *Ccl21* (lymphatics), *Cxcl14* (alveolar fibroblasts) and *Cxcl15* (AT2 cells) (Extended Data Fig. 4h).

**Figure 2.**
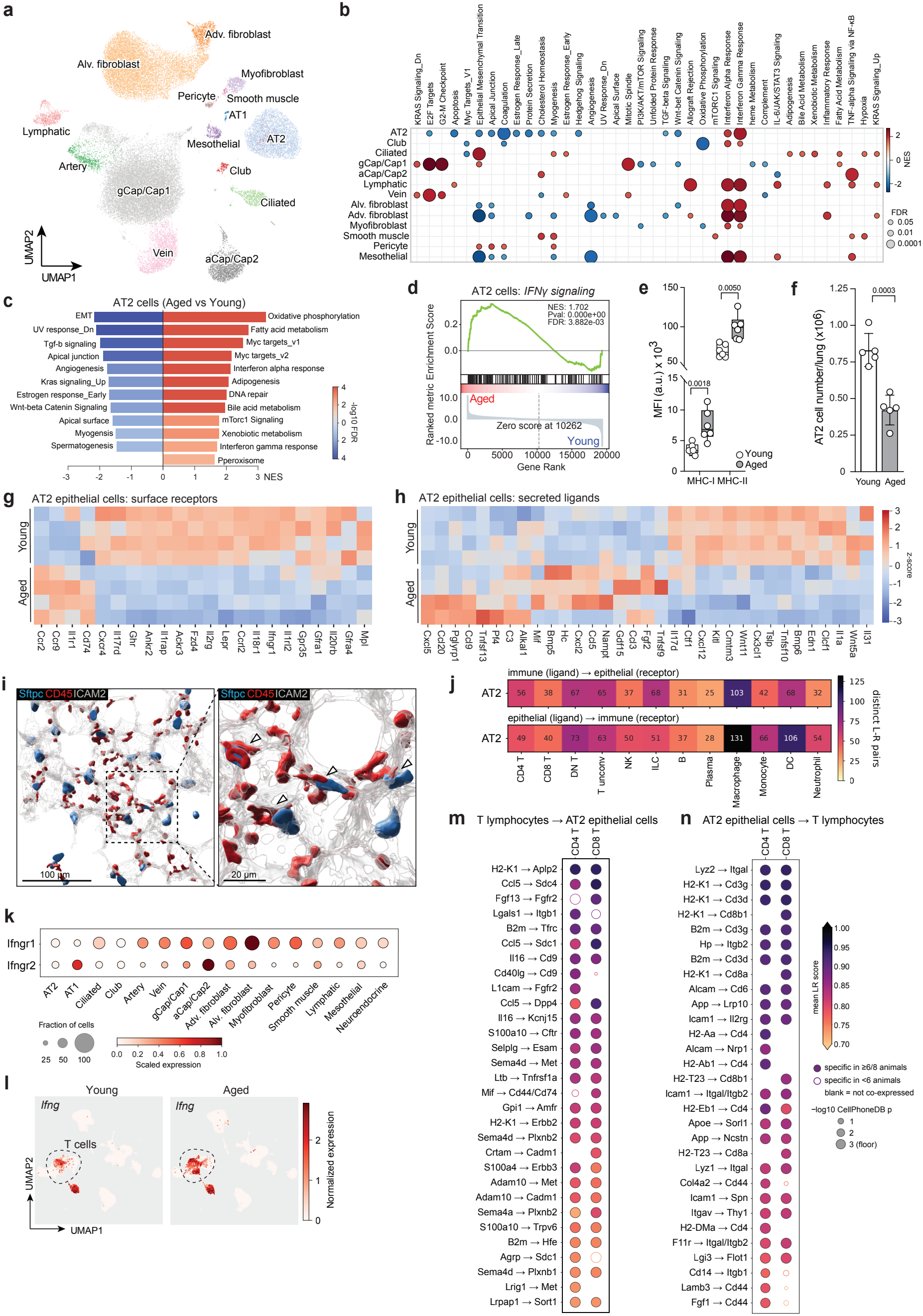
Infiltration by aged immune cells contributes to an inflammatory microenvironment with extensive AT2–lymphocyte communication. **(a)** UMAP embedding of 42,064 total CD45neg (non-immune) lung cells from young and aged mice profiled by scRNA-seq; *n* = 8 merged (4 mice per age group). As in Fig. 1. **(b)** Gene set enrichment analysis (GSEA) of MsigDB Hallmark gene sets in aged versus young cells within each CD45neg population. Dot colour = normalized enrichment score (NES); dot size = FDR. Gene sets reaching FDR < 0.05 are shown (AT1, artery and neuroendocrine clusters failed to reach the FDR threshold). **(c)** Hallmark pathways ranked by NES in sorted aged versus young AT2-cell bulk RNA-seq. Bars left of zero (blue) = suppressed with age; right of zero (red) = induced with age. Bar color represents the *P* value (-log_10_FDR). **(d)** GSEA running-enrichment plot for Hallmark interferon gamma response (IFNγ) in sorted aged versus young AT2 cells; *n* = 5 animals per age group. **(e)** Flow cytometry quantification of surface MHC class I and class II expression on AT2 cells from young (open) and aged (grey) mice, plotted as median fluorescence intensity (MFI). Each symbol represents one mouse with *n* = 6 per group. *P* = Student’s *t*-test, unpaired, two-tailed. **(f)** Absolute AT2 cell number per lung in young and aged animals. Each symbol reflects an individual animal; bars show mean ± s.d. *n* = 5 animals per group. *P* = Student’s *t*-test, unpaired, two-tailed. **(g,h)** Gene-wise z-score-normalized bulk RNA-seq analysis of differentially expressed (*p* < 0.05) **(g)** cell-surface receptors (GO: 0004896) and **(h)** secreted ligands (GO:0005125) in AT2 cells sorted from young and aged mice. *n* = 4 animals per group. **(i)** Confocal imaging (40x) of whole-mount immunofluorescence of cleared lung tissue from an aged mouse stained for SP-C (AT2, cyan), CD45 (immune, red) and ICAM2 (endothelium, white), with 3D surface rendering. The boxed region is enlarged at right; arrowheads mark SP-C⁺ AT2 cells in direct contact with CD45⁺ cells. Scale bars: 100 µm (left), 20 µm (right). Representative image. **(j)** Number of distinct ligand–receptor (L–R) pairs predicted by CellPhoneDB between AT2 cells and each distinct lung-resident immune lineage: immune-derived ligands acting on AT2 receptors (top) and AT2-derived ligands acting on immune receptors (bottom). **(k)** scRNA-seq of *Ifngr1* and *Ifngr2* expression across CD45neg lung populations. Dot size = fraction of positive cells; colour = scaled mean expression. *n* = 8 merged (4 mice per age group). **(l)** *Ifng* expression projected onto the UMAP of total CD45^+^ cells from young and aged mice, as in Fig. 1d. The dashed outline highlights the T lymphocyte clusters. **(m,n)** CellPhoneDB-predicted Ligand–Receptor interactions between AT2 cells and CD4 or CD8 T cells: **(m)** T cell–derived ligands acting on AT2 receptors; **(n)** AT2-derived ligands acting on T cell receptors. Filled circles = interaction specific in ≥6 of 8 animals; open circles, specific in <6 of 8; blank = ligand and receptor not co-expressed. Circle size = −log₁₀ (CellPhoneDB *P*), floored at 3; colour = mean L–R score.

The observation of “morphologically adapted” immune cells confined within the < 6 µm-diameter lumen of alveolar capillaries suggested increased interactions and opportunity for extravasation (Extended Data Fig. 5a). LIANA+ ligand-receptor analysis revealed 1,608 putative interactions between capillary endothelial cells and vascular-resident immune cells (IV-CD45^+^), with endothelial MHC-I/II and T-cell TCR-complex partners at the forefront, alongside IV-CD45-derived ligands (*Ccl5*, *Tgfb1*, *Fgf13, Ltb*) (Extended Data Fig. 5c). Bulk RNA-seq of sorted CD31^+^ endothelial cells confirmed age-associated upregulation of factors mediating immune-cell capture (*Selp*, *Icam1*, *Vcam1*, *L1cam*)^66–68^, crawling (*Itgb2/3/4/8*, *Tln1*)^69–71^, and extravasation (*Fn1*, *Col16a1*, *Ccn2*, *Flna*, *Ptk2b*)^72,73^ (Extended Data Fig. 5d). Concurrently, aged endothelial cells upregulated IFNγ-inducible cytokines involved in immune-cell recruitment (*Ccl7*, *Cxcl9*, *Cxcl10*)^74–76^, and markers of metabolic remodeling and cellular stress (*Gdf10*, *Gdf15*)^77–79^ (Extended Data Fig. 5e). Finally, Gene Set Enrichment Analysis (GSEA) of the aged pulmonary endothelium revealed upregulation of inflammatory/stress pathways (“Interferon alpha/gamma”, “IL6 signaling”, “UPR” and “Apoptosis”), vascular stiffening (“TGFβ-induced EMT”), and a shift to a pro-thrombotic phenotype (“Complement”, “Coagulation”) (Extended Data Fig. 5f). Together, these findings strongly suggest that the aged lung endothelium undergoes molecular reprogramming while simultaneously mediating immune-cell recruitment into the lung parenchyma.

Consequently, we hypothesized that the pro-inflammatory microenvironment driven by aged immune-cell infiltration could fundamentally impair AT2 progenitor function. Indeed, aged AT2 cells exhibited suppression of WNT/β-catenin signaling (*Wnt5a*, *Wnt11*, *Fzd4*), consistent with our previous findings^80^, suggesting diminished baseline regenerative potential (Fig. 2c, g-h). In parallel, aged AT2 cells displayed signs of metabolic reprogramming and elevated cellular stress (“Reactive Oxygen Species”, “DNA damage”, “Unfolded Protein Response”), alongside suppression of immunoregulatory factors *Tnfsf10*/TRAIL, *Il1a*, *Tslp, Cx3cl1* and *Il17d*^81–87^ (Fig. 2c, h). Increased *Il1r1* expression suggested heightened responsiveness to environmental IL-1α/β^88–90^, while upregulation of leukocyte-trafficking receptors (*Ccr2*, *Ccr9*) and a broad repertoire of leukocyte-attracting chemokines (*Ccl3*, *Ccl5*, *Ccl9*, *Ccl20*, *Cxcl2*, *Cxcl5*), together with TNF superfamily ligands (*Tnfsf9*, *Tnfsf13*), indicated increased potential for inflammatory-cell recruitment (Fig. 2g-h). These changes coincided with robust activation of interferon (IFNα/γ) signaling, increased expression of surface MHC-I/II and the chaperone *Cd74* (Fig. 2c–e, g), and a 50% reduction in absolute AT2 cell numbers with age (Fig. 2f). Functionally, compromised barrier integrity (“Apical Junction”, “Apical Surface”)^12,91–93^ and downregulation of angiogenic/vasoregulatory factors (*Cxcl12*, *Kitl, Edn1)*^94–97^ suggested disruption of homeostatic epithelial-endothelial crosstalk (Fig. 2c, h). This shift was further supported by increased expression of stress-associated immunomodulatory factors (*Gdf15*, *Nampt*, *Mif*) and complement components (*C3*, *Hc*/C5), consistent with acquisition of a stress-associated, pro-inflammatory secretory phenotype. Concurrent expression of the *Cxcl12*/*Cxcr4* (SDF-1) axis and *Cxcl1* (Fractalkine) additionally implied altered immune-cell trafficking and disruption of homeostatic epithelial-immune communication^96,98,99^ (Fig. 2h). Collectively, these findings suggest that aging AT2 cells undergo coordinated functional and immunoregulatory reprogramming, increased cellular stress, and a shift toward a pro-inflammatory state with the potential to recruit and modulate local immune populations.

Three-dimensional immunofluorescence confirmed co-localization of AT2 and infiltrating immune cells within the aged parenchyma (Fig. 2i). Consistent with this spatial proximity, LIANA+ communication analysis predicted 1,380 ligand-receptor interactions between AT2 cells and tissue-resident CD45^+^ cells (Fig. 2j), reinforcing the role of both paracrine and contact-dependent signaling. As IFN receptor genes were pleiotropically expressed across pulmonary lineages (Fig. 2k), and T lymphocytes are a primary source of Type II interferon (Fig. 2l), we mapped candidate interactions specifically between AT2 cells and tissue-resident CD4/CD8 T cells (Fig. 2m–n). While dominated by MHC-TCR crosstalk, this analysis identified T cell-derived *Ccl5* signaling to AT2-expressed *Sdc1* (Syndecan-1/CD138), a transmembrane proteoglycan implicated in impaired AT2 self-renewal, defective differentiation, and cellular senescence that may contribute to idiopathic pulmonary fibrosis (IPF) severity^100–102^, as well as *Sdc4* and *Dpp4*^103,104^ (Fig. 2m). Additionally, AT2 cells expressed multiple adhesion and ECM molecules (*Itgav, Col4a2, Icam1, Alcam*) that may mediate CD4 and CD8 T cell attachment (Fig. 2n).

Ultimately, these expression patterns suggest that age-dependent immune accumulation may drive a cell-type-specific pro-inflammatory cascade across endothelial and epithelial AT2 cells that could disrupt homeostasis and compromise alveolar integrity, highlighting the role of IFNγ-secreting T lymphocytes in this process.

### Upregulation of IFNγ correlates with clonally expanded *Gzmk*^+^ CD8 T lymphocytes that directly interact with AT2 cells in the aged lung

Since increased IFNγ production is an intrinsic property of aging CD8 T cells^105–108^, the robust upregulation of MHC-I on aged AT2 cells (Fig. 2e) and expression patterns suggestive of extensive AT2–CD8 communication (Fig. 2j-n) implicate CD8 T cells as potential drivers of hyperactivated IFNγ-signaling in AT2 cells with age (Fig. 2b-c, e). Using *in vivo* CD45-labeling coupled with scRNA-seq, we identified transcriptionally discrete CD8 T-cell subsets based on age and anatomical location (Fig. 3a-b; Extended Data Fig. 6a). Naive CD8 T cells (*Sell*^+^ *Cd44*^−^) were primarily present in the young IV-CD45⁺ compartment and expressed *Ccr7*, which mediates trafficking to lymph nodes and peripheral organs through high endothelial venules in response to CCL19/CCL21 chemokines^40–42,109,110^ (Fig. 3a-c; Extended Data Fig. 6a-b). Canonically cytotoxic effector CD8 T cells (*Tbx21*, *Gzma/b*, *Prf1*) accumulated with age but remained almost exclusively confined to the vasculature (Fig. 3a-c; Extended Data Fig. 6a, c-d). Within the IV compartment both age groups harbored a distinct *Gzmm*^+^ IL-2/IL-18 responsive memory-like/T-vm population (*Il2rb*, *Il18r1, Il7r, Sell, Eomes, Ly6c2b*), and a KLR innate-like effector population, characterized by expression of killer-cell lectin-like receptor genes, increased in aged animals (Fig. 3a-c; Extended Data Fig. 6a, e-f)^111,112^. While we observed accumulation of *Gzmk*^+^ CD8 T cells with age, in alignment with recent reports^113–117^, we additionally documented their shared presence in both IV and TR compartments (Fig. 3a-c; Extended Data Fig. 6g-h). This population exhibited a distinct cytotoxic-effector transcriptional profile with markers of chronic activation (*Nkg7, Tox*, *Tigit*, *Pdcd1*, *Eomes*)^118–123^, coupled with expression of the chemokine *Ccl5*^124–127^ (Extended Data Fig. 6g-h, j). Notably, elevated IFNγ signaling (*Ifng*, *Ifngr*, *Stat1*) in aged TR-CD8 T cells overlapped substantially with the *Gzmk*^+^ *Ccl5*-expressing population demonstrating signs of chronic activation (Extended Data Fig. 6g-k).

**Figure 3.**
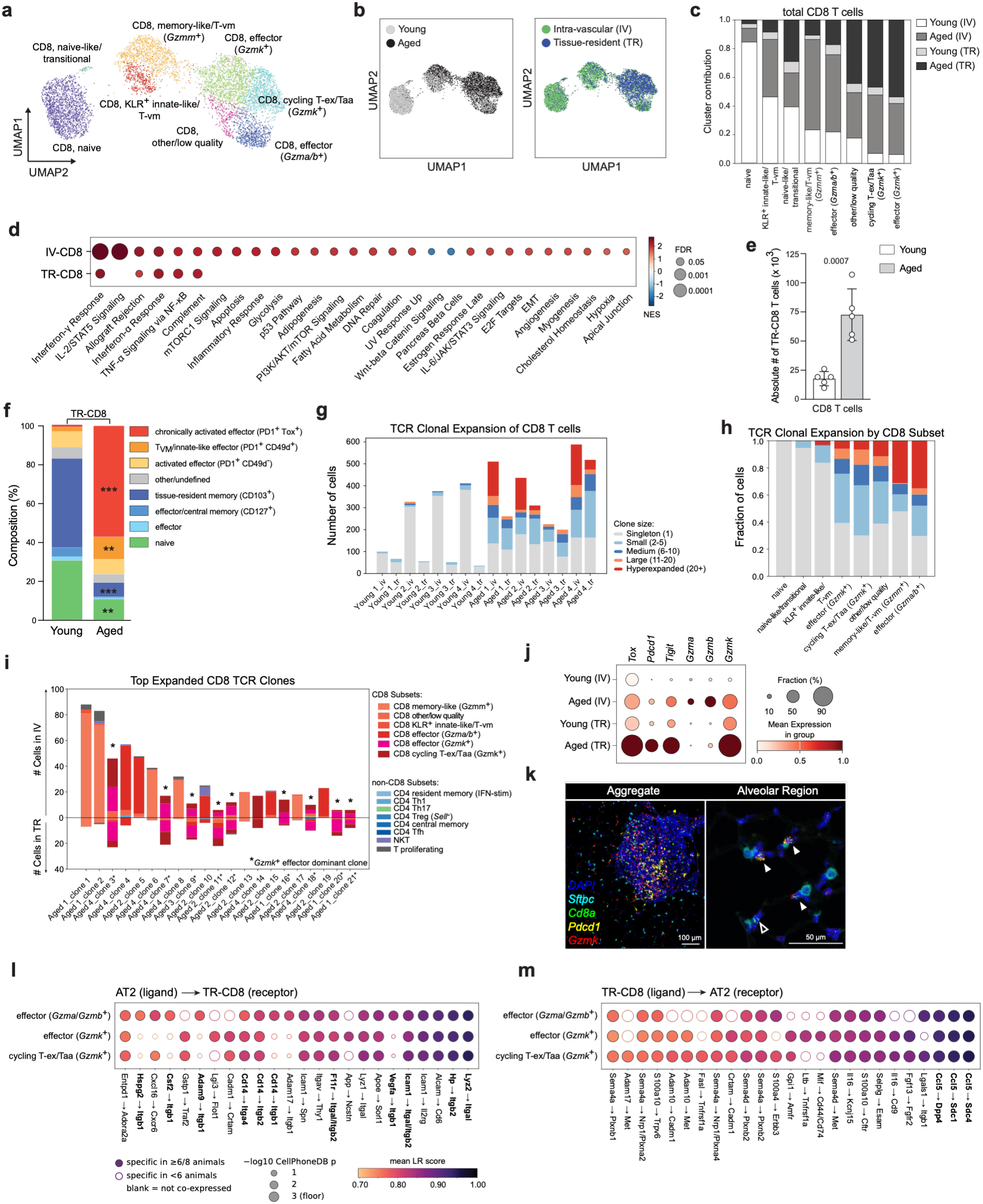
Aging drives accumulation of clonally expanded, *Gzmk*-expressing tissue-resident CD8 T cells that directly interact with AT2 cells. **(a)** UMAP embedding and subset annotation of 6,481 total (IV- and TR-resident) lung CD8 T cells, isolated from young and aged animals (*n* = 4 animals per age). See Fig. 1 and Extended Data Fig. 6-7. **(b)** UMAP embedding of total lung CD8 T cells, as in (**a**), coloured by age (left; 2,555 young = light grey; 3,926 aged = dark grey) and by compartment (right; 4,587 intravascular (IV) = green; 1,894 tissue-resident (TR) = blue) assigned by *in vivo* CD45 labelling, as in Fig. 1b. **(c)** Relative contribution of each age × compartment group to every CD8 cluster: naive (1,741 cells), *Gzmm*^+^ memory-like/T-vm (1,049 cells), cycling *Gzmk*^+^ T-ex/Taa T-pex (960 cells), other/low quality (268 cells), *Gzmk*^+^ effector (1,337 cells), *Gzma*^+^/*Gzmb*^+^ effector (661 cells), KLR innate-like/T-vm (427 cells), naïve-like/transitional (38 cells). **(d)** GSEA of aged versus young CD8 T cells, computed separately for the IV and TR compartments. Dot colour, normalized enrichment score (NES); dot size, FDR. Gene sets failing to reach FDR ≤ 0.05 are omitted in columns. **(e)** Absolute number of TR-CD8 T cells per lung quantified by flow cytometry. Each symbol is one mouse. Bars represent mean ± s.d; *n* = 5 animals per group; *P* = Student’s *t*-test, unpaired, two-tailed. **(f)** Relative composition of lung-resident CD8 T cells in young and aged mice assessed by flow cytometry and plotted as a percentage of total TR-CD8 T cells. *n* = 5 animals per group, as in (**e**).* *P* ≤ 0.005,** *P* ≤0.0005, where *P* = Student’s *t*-test, unpaired, two-tailed. **(g)** TCR clonal expansion of CD8 T cells, separated by individual animal and compartment. Bar height = number of cells; colour = clone size. Clone size: singleton (1), small (2–5), medium (6–10), large (11–20), hyperexpanded (≥20). **(h)** Clone-size distribution across CD8 subsets as a fraction of 6,481 total cells, as in (**a**). **(i)** Top expanded CD8 TCR clones (n = 21), showing cells recovered in the IV (upward) and TR (downward) compartments, and their subset composition. Overlap indicates shared clones between IV and TR. Asterisk (*) marks clones dominated by CD8 *Gzmk*⁺ effector cells. TCR clonal quantification derived from 6,481 total cells, as in (**a**). **(j)** Comparative expression of selected age-associated transcripts in CD8 T cells across young and aged cells in the IV and TR compartments. Dot size = fraction of positive cells; colour = scaled expression by gene. **(k)** Representative image of multiplex single-molecule RNA fluorescence *in situ* hybridization (smFISH) of an aged mouse lung showing an immune aggregate (left) and the alveolar region (right). DAPI (blue), *Sftpc* (cyan), *Cd8a* (green), *Pdcd1* (yellow), *Gzmk* (red). Filled arrowheads highlight *Pdcd1*^+^ *Gzmk^+^ CD8a*^+^ T cells and empty arrowheads mark *Pdcd1*^−^ *Gzmk^−^ CD8a*^+^ T cells adjacent to AT2 (*Sftpc^+^*) epithelial cells. Scale bars: 100 µm (left) and 50 µm (right). **(l,m)** CellPhoneDB-predicted ligand–receptor interactions between AT2 cells and TR-CD8 subsets: **(l)** AT2-derived ligands acting on TR-CD8 receptors, and **(m)** TR-CD8-derived ligands acting on AT2 receptors. Rows correspond to CD8 subsets. Filled circles: interaction specific in ≥ 6 of 8 animals; open circles: specific in < 6 of 8; blank = ligand and receptor not co-expressed. Circle size: −log₁₀(CellPhoneDB *P*), floored at 3; colour: mean L–R score.

Complementary pseudo-bulk RNA-seq showed that CD8 T cells in both IV and TR compartments concordantly shifted towards an activated pro-inflammatory state (Fig. 3d). The IV-response was characterized by IL-2/STAT5 signaling and a broad representation of biosynthetic and metabolic programs, likely more closely reflecting systemic T lymphocyte aging dominated by expansion of *Gzma*^+^/*Gzmb*^+^ terminal effector and memory/T-vm-enriched *Gzmm*^+^ populations^128,129^ (Fig. 3a-c). In contrast, gene sets enriched in TR-CD8 cells were exclusively inflammatory - IFNα and γ, TNF-α signaling and allograft rejection – and nested within the IV response, indicating that the transcriptional program of aged tissue-resident CD8 T cells is likely chiefly restricted by local signals in the lung microenvironment.

To determine which differentiation states account for the age-associated expansion of tissue-infiltrating (TR) CD8 T cells, we quantified distinct subsets by flow cytometry. The average 4-fold increase in total TR-CD8 T-cell numbers in aged animals (Fig. 3e) was driven by expansion of activated (PD1^+^), resident-effector (PD1^+^ CD49d^+^) and chronically activated cytotoxic (PD1^+^ Tox^+^) cellular states (Fig. 3f; Extended Data Fig. 6l). Integration of single-cell T-cell receptor (TCR) V(D)J sequencing with gene-expression profiles (Extended Data Fig. 7a-b) revealed increased clonal expansion, a hallmark feature of T-cell aging^115,130,131^, in both IV- and TR-derived CD8 cells with age (Fig. 3g; Extended Data Fig. 7b-c). Within the IV compartment, clonal expansion was primarily driven by *Gzmm*^+^ memory-like/T-vm and canonically cytotoxic (*Gzma*^+^ *Gzmb*^+^) populations, whereas *Gzmk*^+^ effector and chronically activated subsets dominated clonally expanded TR populations (Fig. 3b-c, h-i). Clonal sharing between IV and parenchymal compartments increased nearly tenfold, from 1.9% ± 0.5% in young to 18.5% ± 6.5% in aged animals, driven predominantly by *Gzmk*^+^ effector clones exhibiting increased repertoire diversity, indicative of cross-compartment oligoclonal expansion (Extended Data Fig. 7c). Conversely, naive IV-CD8 T-cell clones showed reduced diversity with age, consistent with thymic involution-associated repertoire contraction^115,130,132–134^ (Extended Data Fig. 7d).

To gauge the potential for direct communication between these age-associated CD8 T-cell populations and AT2 epithelial cells, we mapped their spatial localization using smFISH. Aged lungs showed accumulation of *Pdcd1 Gzmk* co-expressing CD8 T cells within tertiary lymphoid aggregates in the lung parenchyma and in direct contact with AT2 cells in the alveolar region (Fig. 3j-k). Complementary ligand-receptor analysis identified multiple integrins (*Itgb1*, *Itgb2*, *Itga4*, *Itgal*) as potential mediators of CD8 T-cell “tethering” to AT2 cells (Fig. 3l), while AT2 cells expressed Syndecan-family receptors (*Sdc1*, *Sdc4*) and immunomodulatory *Dpp4*^135,136^, which bind *Ccl5*, the chemokine enriched in *Ifng^+^ Gzmk^+^* CD8 T cells (Fig. 3m).

Taken together, our findings reveal age-associated systemic expansion and tissue infiltration by a distinct, clonally expanded *Gzmk^+^* CD8 T-cell population with an IFNγ-associated effector phenotype. Its increased representation in the aged lung, together with spatial proximity to AT2 cells and potential engagement through integrin-mediated and CCL5-associated receptor interaction, suggests a direct route for CD8 T cell-epithelial communication. We propose that this age-associated CD8 T-cell population contributes to localized IFNγ-signaling hyperactivation with the potential to promote AT2 dysfunction in the aging lung.

### CD4 T lymphocytes interacting with AT2 cells in the aged lung exhibit distinct polarization phenotypes and clonal expansion of interferon-γ-producing cells

In addition to age-dependent changes in the CD8 T cell population, our scRNA-Seq analysis also revealed extensive molecular heterogeneity among CD4 T cells, with distinct transcriptional states shaped by both age and location (Fig. 4a; Extended Data Fig. 8a-h). The IV-CD4 subset was dominated by naive cells (*Sell, Lef1*, *Foxp1*), predominantly abundant in young animals and expressing *Ccr7*, indicating active CCL19/CCL21-directed trafficking^41,42,109,110^. In contrast, both aged IV- and TR-CD4 fractions were enriched in effectors expressing the VCAM1- and fibronectin-ligand VLA-4 (*Itga4*, *Itgb1*), the primary driver of T-cell migration across activated endothelium in inflamed tissues^68,72^, suggesting increased specialization for endothelial crosstalk and tissue-retention (Fig. 4a-c; Extended Data Fig. 8a-b). Furthermore, aged endothelial cells upregulated expression of the counterpart receptors, *Vcam1* and fibronectin (*Fn1*) (Extended Fig. 5d). The TR-CD4 fraction encompassed diverse effector and regulatory lineages, including quintessentially IFNγ-producing T helper 1 (Th1; *Tbx21*, *Nkg7*, *Ctsw*) expressing the homing receptor for CXCL9/10 (*Cxcr3*), T helper 17 (Th17; *Rorc*, *Ccr6*, *Cxcr6*), T follicular helper (Tfh; *Bcl6, Il21, Cxcr5, Pd1*) and regulatory T cells (Tregs; *Foxp3*, *Il2ra, Ctla4*) (Fig. 4a-c; Extended Data Fig. 8a-g). Notably, the accumulation of Tfh cells aligned with our observation of organized FDC/B cell-rich follicular structures in the lung parenchyma of aged animals (Fig. 1a). In addition, aged CD4 T cells also displayed widespread upregulation of *Ifngr1* across subsets, together with increased expression of IFNγ-responsive genes (*Stat1*, *Cxcr3*) (Extended Data Fig. 8h-i). These findings suggest concurrent acquisition of IFNγ-responsive and pro-inflammatory effector-associated states. Despite compositional heterogeneity, pseudo-bulk RNA-seq revealed concordant transcriptional remodeling of the IV- and TR-CD4 compartments (Fig. 4d). Both populations upregulated “IL-2/STAT5 Signaling” and “TNFα_Signaling_via_NF-κB”, with concurrent enrichment of “IL-6/JAK/STAT3 Signaling”, which promotes Th17 differentiation and can antagonize Treg function, further supporting an age-associated shift toward chronic inflammatory CD4 T-cell activity^137–141^ (Fig. 4c–d; Extended Data Fig. 8i).

**Figure 4.**
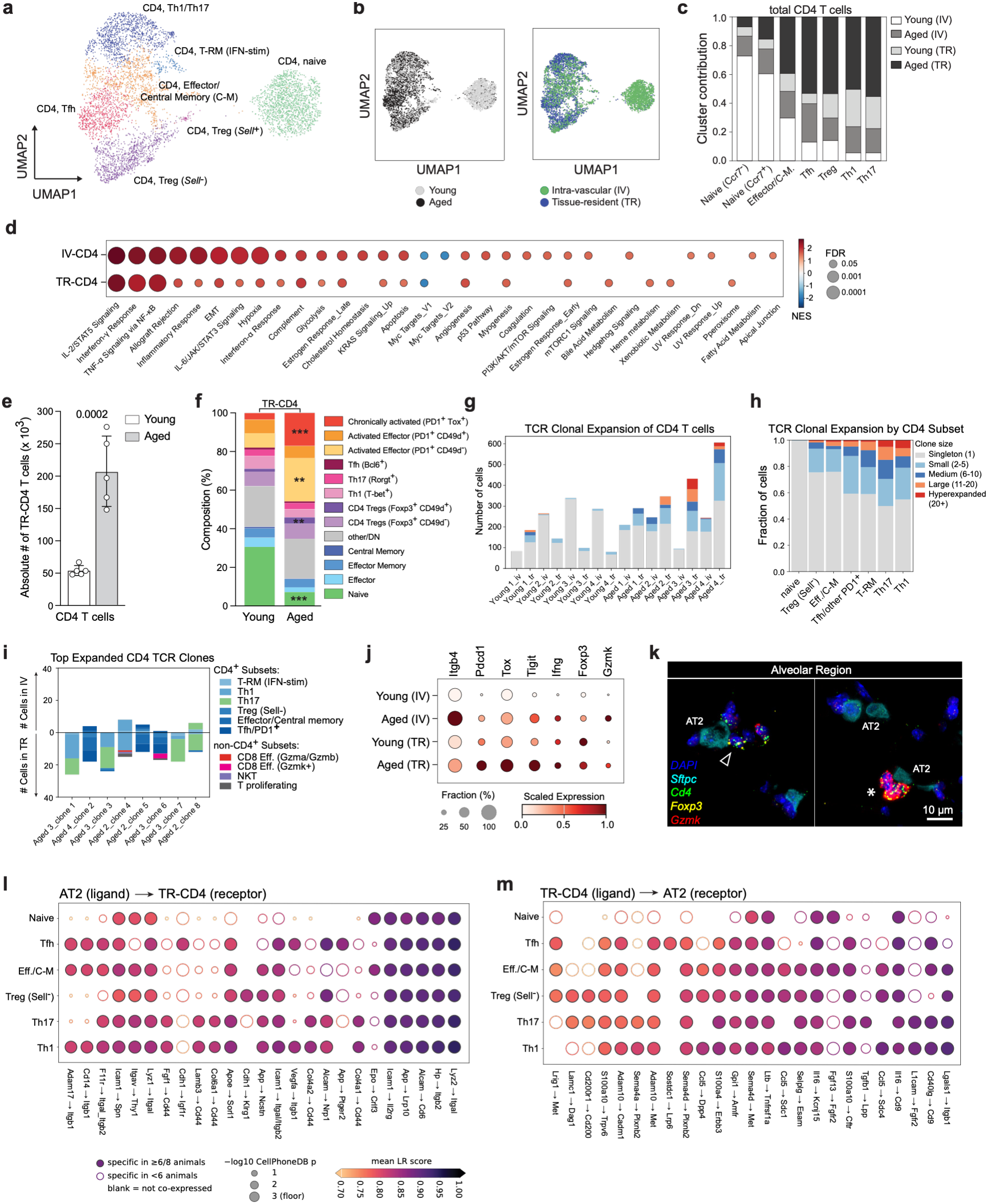
Aged tissue-resident CD4 T cells directly engage AT2 cells and demonstrate clonal expansion of Th1/Th17 polarization states. **(a)** UMAP embedding and subset annotation of 5,350 total (IV- and TR-resident) lung CD4 T cells, derived from young and aged animals (n = 4 animals per age). See Fig. 1b and Extended Data Fig. 7-8. **(b)** UMAP embedding of total lung CD4 T cells, as in (**a**), coloured by age (left; 2,238 young = light grey; 3,112 aged = dark grey) and by compartment (right; 2,592 intravascular (IV) = green; 2,758 tissue-resident (TR) = blue, assigned by *in vivo* CD45 labelling, as in Fig. 1b. **(c)** Relative contribution of each age × compartment to every CD4 cluster: naive (1,485 cells), effector/central memory (933 cells), chroniclly activated effector (739 cells), Treg (948 cells), Th1 and Th17 (1,132 total cells). **(d)** GSEA of aged versus young CD4 T cells, computed separately for the IV and TR compartments. Dot colour, normalized enrichment score (NES); dot size, FDR. Gene sets failing to reach FDR ≤ 0.05 are omitted by cell source, IV or TR where applicable. **(e)** Absolute number of TR-CD4 T cells per lung quantified by flow cytometry: Young = 5.4E4 ± 6.3E3; Aged = 2E5 ± 4.7E4. Each symbol is one mouse. Bars reflect the mean ± s.d; *n* = 5 animals per group; *P* = Student’s *t*-test, unpaired, two-tailed. **(f)** Relative composition of lung-resident CD4 T cells in young and aged mice, assessed by flow cytometry and plotted as a percentage of total TR-CD4 T cells. *n* = 5 animals per group, as in (**e**).* *P* ≤ 0.005,** *P* ≤ 0.0005, where *P* = Student’s *t*-test, unpaired, two-tailed. **(g)** TCR clonal expansion of CD4 T cells, plotted for individual animals and by compartment (Young 1–4 and Aged 1–4, IV and TR). Bar height = number of cells; colour = clone size. **(h)** Clone-size distribution across CD4 subsets as a fraction of 5,350 total cells, as in (**a**). Clone size: singleton (1), small (2–5), medium (6–10), large (11–20), hyperexpanded (≥20). **(i)** Top expanded CD4 TCR clones, showing cells recovered in the IV (upward) and TR (downward) compartments, and their subset composition. Overlap indicates shared clones between IV and TR compartments. TCR clonal quantification derived from 5,350 total cells, as in (**a**). **(j)** Comparative expression of select age-associated transcripts in CD4 T cells across young and aged cells in the IV and TR compartments. Dot size = fraction of positive cells; colour = scaled expression by gene, as in (**a**). **(k)** Representative image of multiplex single-molecule RNA fluorescence *in situ* hybridization (smFISH) of an aged lung: DAPI (blue), *Sftpc* (cyan), *Cd4* (green), *Foxp3* (yellow), *Gzmk* (red). AT2 cells (*Sftpc*) are labelled. Left: arrowhead denotes a *Foxp3*^+^ *CD4*^+^ Treg adjacent to an AT2 cell; right: asterisk highlights a grouping of *Gzmk*^+^ CD4 T cells adjacent to an AT2 cell. 10 µm scale bar. **(l,m)** CellPhoneDB-predicted ligand–receptor interactions between AT2 cells and TR-CD4 subsets: **(l)** AT2-derived ligands acting on TR-CD4 receptors, and **(m)** TR-CD4-derived ligands acting on AT2 receptors. Rows represent CD4 subsets. Filled circles: interaction specific in ≥6 of 8 animals; open circles: specific in <6 of 8; blank = ligand and receptor not co-expressed. Circle size: −log₁₀(CellPhoneDB *P*), floored at 3; colour = mean L–R score.

To quantify the age-associated expansion of individual effector subsets, we used *in vivo* CD45 labelling and flow cytometry to characterize the TR-CD4 landscape. The 4-fold increase in absolute numbers of TR-CD4 T cells in aged lungs (Fig. 4e) was driven by expansion of Th1 (T-bet^+^) and Th17 (ROR*γ*t^+^) polarization states, CD49d^+^ tissue-associated Tregs (Foxp3^+^), and activated (PD1^+^) and chronically stimulated (PD1^+^ TOX^+^) CD4 populations (Fig. 4f; Extended Data Fig. 8i). To ascertain whether this accumulation reflected age-associated clonal expansion and TCR repertoire remodeling, we integrated single-cell TCR V(D)J sequencing with gene-expression-based cell annotations across IV and TR compartments (Extended Data Fig. 7).

In contrast to the pronounced clonal expansion observed in aged IV- and TR-CD8 T cells (Fig. 3g), CD4 T-cell expansion was largely restricted to the tissue-resident compartment. Young animals showed minimal expansion in either location, while aged IV-CD4 cells contained only modestly expanded clones (2-10 cells) (Fig. 4g). Analysis of clonal inequality using the Gini index revealed pronounced subset-specific differences in age-associated expansion (Extended Data Fig. 8e). Naive CD4 T cells, irrespective of age and location, retained the greatest clonal diversity, whereas aged TR-CD4 populations showed extensive clonal expansion, particularly in tissue-resident memory (T-RM), Tfh/other PD1^+^, Th1 and Th17 subsets (Fig. 4h; Extended Data Fig. 7e). Shannon diversity analysis further revealed increased clonal diversity among Tfh/other PD1^+^ in both compartments, while central memory (C-M) and Treg populations exhibited increased diversity selectively in the TR compartment (Extended Data Fig. 7f). Consistently with age-related repertoire contraction^130,142^, naive IV-CD4 T cell cells also exhibited reduced clonal diversity in aged mice (Extended Data Fig. 7e-f). Strikingly, tracing the most expanded clones revealed animal-specific TCRs and dominant differentiation states which, unlike expanded CD8^+^ clones, were largely restricted to the TR compartment, with only minor representation in circulation (Fig. 4i).

To establish how the accumulation of aged pro-inflammatory and activated CD4 lymphocytes might impact the pulmonary epithelium, we used smFISH to map their spatial distribution within the aged lung parenchyma. Both Tregs (*Foxp3*) and Granzyme K-expressing (*Gzmk*) CD4 T cells were detected in immediate proximity to AT2 cells (*Sftpc*) in the alveolar region, suggesting opportunity for direct intercellular communication (Fig. 4j-k); identification of rare *Gzmk*^+^ CD4 T cells aligned with recent mapping of these cells in the context of intestinal inflammation and psoriatic arthritis with, as yet, unexplored consequences^143–145^. Consistently with this spatial association, LIANA+ ligand-receptor analysis identified 105 potential communication pairs between AT2 cells and distinct TR-CD4 subsets (Fig. 4l-m). Prominent among the AT2-derived ligands were the cell-adhesion glycoprotein *Alcam*, which interacts with T-cell *Cd6* and *Nrp1* to support immune-synapse formation and T-cell proliferation^146,147^, and IFNγ-inducible *Icam1*, which engages multiple T-cell adhesion and signaling partners, including *Spn* (CD43), the *Itgal/Itgb2* complex (LFA-1) and *Il2rg* (CD132)^148–151^ (Fig. 4l). Additionally, AT2 cells expressed *Itgav* (CD51), a potential binding partner of *Thy1*, and multiple extracellular matrix ligands (*Col4a1*, *Col4a2*, *Col6a*) of *Cd44*, highly expressed by activated effector and memory subsets of CD4 T cells (Fig. 4l). Conversely, expanded TR-memory, Treg and Th1 cells expressed the *Ccl5* chemokine (RANTES), potentially sequestered by AT2-derived *Sdc1* (Syndecan-1/CD138), a transmembrane proteoglycan implicated in impaired AT2 self-renewal, differentiation, and cellular senescence^10,100–102^ (Fig. 4m). Finally, all TR-CD4 subsets showed potential interaction with AT2 cells through *Il16*-*Cd9*, a signaling axis implicated in inflammatory-cell activation and tissue fibrosis^152–154^ (Fig. 4m).

Collectively, these observations suggest that aging drives the accumulation and clonal expansion of germinal center Tfh cells, and tissue-resident CD4 T-cell populations with distinct pro-inflammatory phenotypes, particularly IFNγ-secreting Th1 and Th17 effectors. Their physical proximity to AT2 cells and extensive predicted interactions identify multiple routes of epithelial-immune communication, implicating aged CD4 T cells as key contributors to the chronic inflammatory microenvironment and IFN*γ*-signaling upregulation in aged AT2 cells.

### Depletion of T lymphocytes in aged mice reverses AT2 transcriptional profiles and restores AT2 cell numbers

Given the accumulation of chronically stimulated, IFNγ-producing T-cell populations in aged lungs and their close spatial association with AT2 cells in the alveolar region, we hypothesized that aged T cells contribute to epithelial inflammatory activation and the AT2 cell decline. To test this, we selectively depleted CD4 or CD8 cells in aged mice (Fig. 5a). Both interventions achieved near-complete clearance of targeted populations in peripheral blood (Fig. 5b-c) and substantially reduced lung-resident subsets, with CD4 and CD8 populations decreasing by 90% and 73%, respectively (Fig. 5d, f). Absolute numbers of resident γδ T cells, B and myeloid cells remained unchanged, supporting the specificity of depletion (Extended Data Fig. 9a-b). Notably, the phenotypic composition of residual T-cell populations was altered. Remaining TR-CD4 cells exhibited reduced exhaustion-associated features and relative enrichment of effector memory (CD44^hi^ CD62L^−^ CD127^+^) and Th17 (RORγt^+^) subsets (Fig. 5e). Similarly, residual TR-CD8 cells showed a shift away from a chronically activated/exhausted (PD1^+^ TOX^+^) to an activated effector (PD1^+^ TOX^−^) phenotype, with a concurrent relative enrichment in effector cells (CD44^hi^ CD62L^−^ CD127^−^) (Fig. 5g).

**Figure 5.**
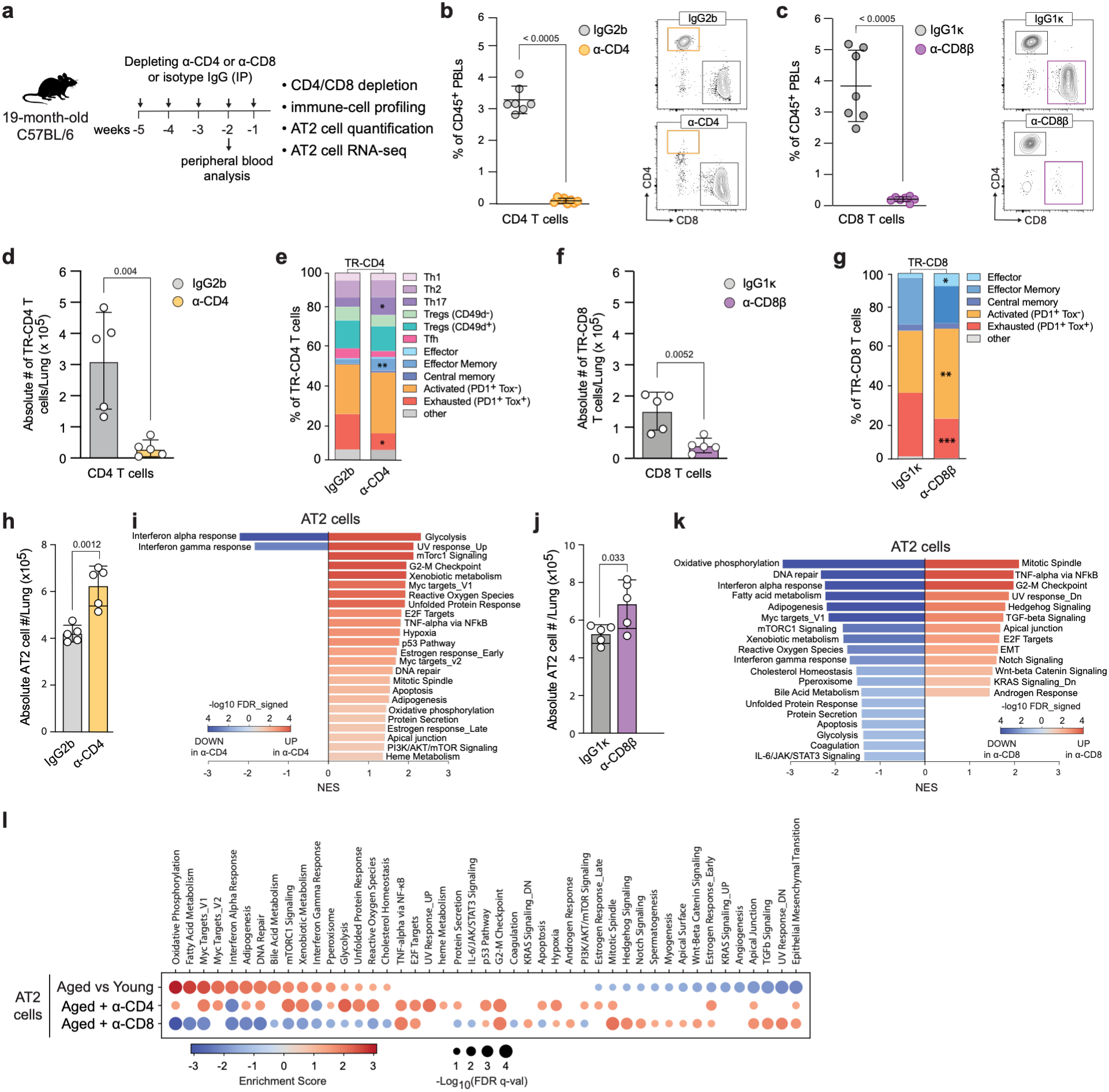
Depleting either CD4 or CD8 T cells in aged mice restores AT2 cell numbers and reverses specific modules of the aged AT2 transcriptional program. **(a)** Experimental design: 19-month-old C57BL/6J mice received weekly intraperitoneal injections of depleting anti-CD4, anti-CD8β or corresponding isotype-control IgG antibodies over five weeks. Peripheral blood leukocytes (PBLs) were sampled to confirm depletion. Lung tissue was then assessed by flow cytometry for efficiency of TR-CD4/CD8 depletion, profiled for immune-cell composition by flow cytometry, AT2 cell quantification and RNA-seq profiling of sorted AT2 cells. **(b,c)** Depletion efficiency in peripheral blood after 4 weeks of treatment: **(b)** CD4 T cells as a percentage of CD45⁺ PBLs following anti-CD4 (*n* = 8) or IgG2b (*n* = 7), and **(c)** CD8 T cells as a percentage of CD45⁺ PBLs following anti-CD8β (*n* = 8) or IgG1κ (*n* = 7) treatment. Each symbol is one mouse; the bar graph shows mean ± s.d. *P* = Student’s *t*-test, unpaired, two-sided. Representative flow plots at right, with the quantified gate boxed. **(d)** Absolute number of tissue-resident (TR) CD4 T cells per lung after isotype (3.13 × 10^5^) or anti-CD4 treatment (3.12 × 10^4^), quantified by flow cytometry. *n* = 5 per group; bar graph represents mean ± s.d. *P* = Student’s t-test, unpaired, two-tailed. **(e)** Relative composition of the residual TR-CD4 compartment, as a percentage of total TR-CD4 T cells, as in (**d**). Stacked bars reflect the mean value per subtype. *P* = Student’s t-test, unpaired, two-tailed, where *P* ≤ 0.05,* *P* ≤ 0.005. **(f)** Absolute number of tissue-resident (TR) CD8 T cells per lung after isotype (1.52 × 10^5^) or anti-CD8β treatment (4.14 × 10^4^), quantified by flow cytometry. *n* = 5 per group; bar graph represents mean ± s.d. *P* = Student’s t-test, unpaired, two-tailed. **(g)** Relative composition of residual TR-CD8 T cells, as a percentage of total TR-CD8 T cells, as in (**f**). Stacked bars reflect the mean value per subtype. *P* = Student’s t-test, unpaired, two-tailed, where *P* ≤ 0.05,* *P* ≤ 0.005 and** *P* ≤ 0.0005. **(h)** Absolute AT2 cell number per lung after IgG2b isotype (4.2E5 ± 2.9E4) or anti-CD4 (6.23E5 ± 6.9E4) treatment. *n* = 5 per group; bar graph represents mean ± s.d. **(i)** Hallmark pathways ranked by enrichment score in AT2 cells sorted from CD4 T cell-depleted (α-CD4) versus isotype-treated aged mice. A positive enrichment score indicates higher expression in the CD4-depleted group. A negative enrichment score indicates lower expression in the CD4-depleted group. **(j)** Absolute AT2 cell number per lung after IgG1 isotype (5.26E5 ± 4E4) or anti-CD8 (6.85E5 ± 1E5) treatment, quantified by flow cytometry. *n* = 5 per group; bar graph represents mean ± s.d. *P* = Student’s t-test, unpaired, two-tailed. **(k)** As in **(i)**, for anti-CD8β versus isotype. **(l)** Comparison of Hallmark gene set enrichment in AT2 cells across chronological aging (aged vs. young, as in Fig. 2c), CD4 T-cell depletion (anti-CD4 vs. isotype), and CD8 T-cell depletion (anti-CD8β vs. isotype) in aged mice. Dot colour reflects enrichment score; dot size = −log₁₀(FDR q-value).

To determine the respective contribution of CD4 and CD8 T cells to AT2 homeostasis with age, we quantified AT2 cell abundance by flow cytometry and profiled their transcriptional responses following selective T-cell subset depletion (Fig. 5a). Both interventions significantly increased AT2 cell numbers relative to isotype-treated controls, by 48% following CD4 depletion and 32% following CD8 depletion (Fig. 5h, j). However, transcriptional profiling revealed distinct effects on AT2 cell identity. CD4 depletion selectively attenuated age-associated “Interferon alpha” and “Interferon gamma” signatures, with comparatively minimal effect on other age-associated transcriptional programs (Fig. 5i, l). In contrast, CD8 depletion not only suppressed both interferon-response pathways, but also elicited broader transcriptional remodeling, attenuating multiple stress-associated signatures while simultaneously restoring key pathways involved in AT2 maintenance, including WNT/β-catenin and Hedgehog signaling (Fig. 5k, l).

Collectively, these results demonstrate that accumulating CD4 and CD8 T cells contribute to age-associated AT2 dysregulation, and through partially distinct mechanisms. While both populations support increased interferon signaling, CD8 T cells exert broader effects on alveolar epithelial stress responses and regenerative homeostasis. Their depletion, similarly to CD4 T cells, increases AT2 cell abundance and reverses select features of the aging-induced transcriptional state. Clearing these aged T cell subsets reverses IFNγ signaling and multiple AT2 aging signatures, highlighting pro-inflammatory and chronically stimulated T lymphocytes as key mediators of alveolar progenitor aging. While this implicates accumulating T lymphocytes as important contributors to AT2 cell aging, different T-cell lineages exert qualitatively distinct effects, with potentially different implications for therapeutic strategies targeting immune-epithelial communication.

### Targeting T-cell mediated lymphotoxin-β pathway hyperactivation attenuates age-associated AT2 cell molecular dysregulation

The observed recruitment of immune cells by the aged pulmonary microvasculature (Extended Data Fig. 5a-e), together with the identification of extensive interactions between infiltrating immune cells and epithelial cells (Fig. 2g-n), led us to investigate the potential bidirectional crosstalk between aged TR-CD45^+^ T lymphocytes and AT2 cells. Given the accumulation of T lymphocytes within aged lungs and the prominent upregulation of IFNγ-signaling in aged AT2 cells (Fig. 2b-d), we focused on understanding T-AT2 cell communication.

Consistent with the established role of lymphotoxin-β receptor (LTβR) signaling in lymphoid neogenesis^44,155–158^, we observed enrichment of *Ltb*-expressing cells within *Ptprc*^+^ immune aggregates, accompanied by *Ltbr* expression by the surrounding and intercalating epithelial compartment of the aged lung (Fig. 6a-b; Extended Data Fig. 2g, i). B and T lymphocytes represented the key cellular sources of *Ltb* within lung-infiltrating CD45^+^ cells (Fig. 6b-c). Although the frequency of *Lt*α^+^ *Lt*β^+^ signal-sending cells increased with age, aged tissue-resident CD4 and CD8 T cells showed particularly prominent expression of *Lt*β (Fig. 6c; Extended Data Fig. 9f-g). While the broad pattern of *Ltbr* expression across cells constituting the lung parenchyma identified multiple potential signal-receiving populations, flow cytometry confirmed uniform surface expression of LTβR protein on AT2 cells (Fig. 6e-f). Consistently with increased exposure to lymphocyte-derived LTα_1_LTβ_2_, aged AT2 cells also exhibited increased expression of genes associated with LTβR signaling (Fig. 6g; Extended Data Fig. 9d-e).

**Figure 6.**
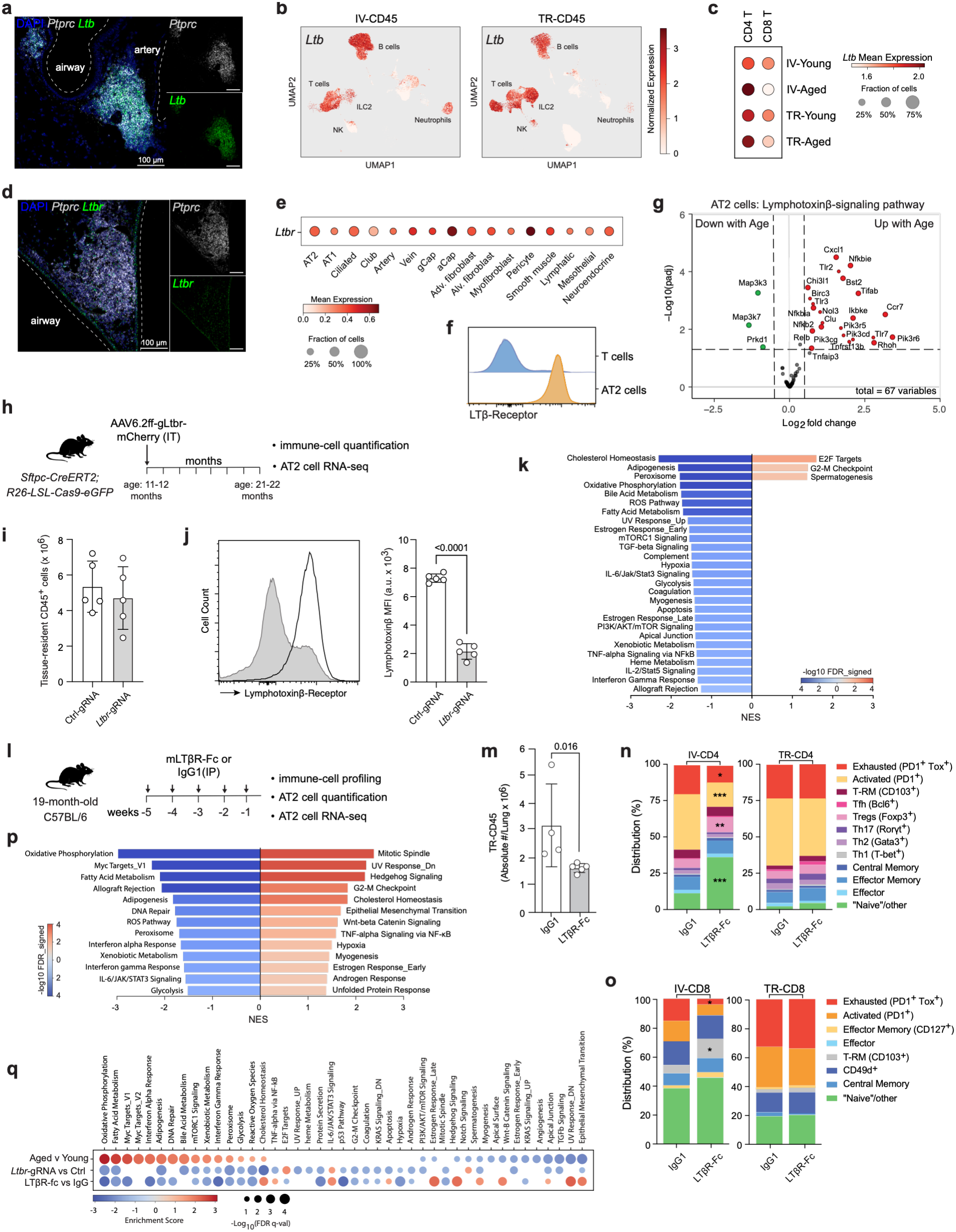
Genetic and pharmacologic targeting of LTβR signaling restores AT2 transcriptional programs during aging. **(a)** *Ltb* expression. Representative images of multiplex single-molecule RNA *in situ* hybridization (smRNA-FISH) of an aged mouse lung showing airway-adjacent immune aggregates infiltrating the alveolar region. Left: DAPI (blue), *Ptprc* (*Cd45*, grey), *Ltb* (green). See **Extended Data Fig. 2i** for the corresponding image with all markers included. **(b)** *Ltb* expression projected onto UMAP embeddings of IV-CD45 and TR-CD45 immune cells, as in Fig 1d. **(c)** *Ltb* expression in CD4 and CD8 T cells split by compartment and age. Dot size = fraction of cells expressing; colour = mean expression. Subsetted on CD4 and CD8 lymphocytes in Fig. 1d. **(d)** *Ltbr* expression. Representative images of multiplex single-molecule RNA *in situ* hybridization (smFISH) of an aged mouse lung showing DAPI (blue), *Ltbr* (green), *Ptprc* (grey), illustrating *Ltbr* exclusion from *Ptprc*^+^ immune cells and *Ltbr* expression by *Ptprc*^−^ endothelial and epithelial cells intercalated within immune-rich (*Ptprc*^+^) aggregates in the alveolar region of the aged lung. See **Extended Data Fig. 2i** for the corresponding image with all markers included. **(e)** *Ltbr* expression across 16 CD45⁻ lung populations, assessed by scRNA-seq (as in **Fig.1b** and Fig. 2a). Dot size = fraction of cells expressing; colour = mean expression. **(f)** Flow cytometry detection of surface LTβ-receptor protein on T cells and AT2 cells, validating mRNA-based cell type-specific expression of *Ltbr* in **(d)**. Histogram depicts concatenated staining from *n* = 5 young (4-months-old) mice. **(g)** Volcano plot of Lymphotoxin-β signaling-pathway genes (67 genes) - obtained from the Ingenuity Pathway Analysis (IPA) Software (Qiagen) [33149305].-in AT2 epithelial cells sorted from young (4 months) and aged animals (20 months), with *n* = 5 per age group. Dashed lines represent significance (-Log_10_(padj) ≤ 1.5) and fold-change (Log_2_ ≤ 0.5) thresholds. **(h)** Experimental design of LTβR genetic targeting in AT2 cells: *Sftpc-CreERT2; R26-LSL-Cas9-eGFP* mice at 12 months of age received 2 x 200mg/kg Tamoxifen (IP) to induce Cas9 protein expression in AT2 epithelial cells, followed by intratracheal administration of AAV6.2ff-g*Ltbr*-mCherry or empty vector control. Mice were analysed at 21 months. See Fig. 6i**-k**, below. **(i)** Absolute quantification of tissue-resident CD45⁺ immune cells per lung in control-gRNA versus *Ltbr*-gRNA mice. *n* = 5 animals per group. Student’s *t* -test, unpaired, two-tailed (*P* ≥ ns). **(j)** Surface Lymphotoxin-β receptor on AT2 cells in empty vector control (open) versus *Ltbr*-gRNA (grey) recipient mice, with corresponding median fluorescence intensity (MFI) quantification at right. *n* = 5 per group; *P* = Student’s *t* -test, unpaired, two-tailed. **(k)** GSEA of Hallmark pathways in AT2 cells sorted from *Ltbr*-gRNA versus empty vector control mice, as above. Gene sets are ranked by NES and coloured by *P* value. See **Extended Data Fig. 9h**. **(l)** Experimental design of pharmacologic Lymphotoxin β-pathway inhibition: 19-month-old C57BL/6J mice received once-weekly intraperitoneal mLTβR-Fc recombinant decoy-receptor protein or isotype IgG1 by intraperitoneal injection (IP) over five weeks. See **Extended Data Fig. 9-j**. **(m)** Absolute quantification of total tissue-resident CD45⁺ cells per lung after IgG1 (3.2E6 ± 1.5E6) or LTβR-Fc (1.63E6 ± 1.67E5) treatment. *n* = 4 in the IgG1 and *n* = 5 in the LTβR-Fc group. *P* = Mann-Whitney test, non-parametric, unpaired, two-tailed. **(n,o)** Relative distribution of phenotypic subsets of **(n)** IV-CD4 and TR-CD4 subsets, and **(o)** IV-CD8 and TR-CD8 subsets after IgG1 or LTβR-Fc treatment. *P* = Student’s *t* -test, unpaired, two-tailed, where *P* ≤ 0.05,* *P* ≤ 0.005 and** *P* ≤ 0.0005. **(p)** GSEA of Hallmark pathways in AT2 cells sorted from LTβR-Fc- versus IgG1-treated mice. *N* = 5 per treatment group. Gene sets are ranked by NES and coloured by *P* value. **(q)** Compiled GSEA of Hallmark pathway enrichment in AT2 cells across three contrasts: aged versus young (as in Fig 2), *Ltbr*-gRNA versus control vector, and LTβR-Fc versus IgG1. Dot colour = enrichment score; dot size = −log₁₀(FDR q-value).

Following the observation of pleiotropic *Ltbr* expression by multiple cell types of the lung parenchyma, we harnessed CRISPR-Cas9 gene editing to selectively target *Ltbr* in AT2 cells. AAVs of the AAV6.2ff serotype carrying gRNAs targeting the *Ltbr* locus were administered intratracheally to approximately 11-month-old *Sftpc-CreERT2;R26-LSL-Cas9-eGFP* mice, which were then aged for an additional 10-11 months (Fig. 6h). At 21 months, control and experimental mice showed comparable levels of immune-cell infiltration (Fig. 6i). Despite only 70% editing efficiency, as reflected by surface LTβR protein levels, the impact on the transcriptional profile of AT2 cells was profound (Fig. 6j-k). While many age-associated metabolic, stress and inflammatory pathways were repressed following *Ltbr* genetic deletion, developmental and homeostatic pathways associated with AT2 cell maintenance, including WNT/β-catenin and Hedgehog signaling, and pathways related to epithelial organization remained unchanged (Fig. 6k). Notably, Gene Ontology (GO) analysis revealed broad suppression of translation, protein biosynthesis, and mitochondrial function in LTβR-deficient AT2 cells (Extended Data Fig. 9d).

These findings indicate that genetic deletion of *Ltbr* in AT2 cells attenuates inflammatory and stress-related transcriptional programs but fails to restore homeostatic pathways compromised during aging. The broad suppression of translational, metabolic and mitochondrial programs following receptor deletion furthermore suggests that basal LTβR signaling may contribute to AT2 cellular homeostasis. Therefore, while chronic LTβR activation, likely resulting from age-related accumulation of *Ltb*-expressing lymphocytes (Extended Data Fig. 9d-f), is associated with inflammatory activation and suppression of AT2 maintenance pathways, complete inhibition of LTβR signaling may disrupt critical homeostatic processes. This raises the possibility that LTβR signaling plays a context- and activity-dependent role in preserving the AT2 cell state.

Consequently, we postulated that pharmacological modulation of LTβR signaling, rather than complete inactivation, may attenuate the effects of age-associated hyperactivation while preserving its potential contribution to homeostasis. To test this, we inhibited the LTα_1_β_2_–LTβR interaction using a recombinant LTβR-Fc decoy receptor (Fig. 6l; Extended Data Fig. 9i-j). Treatment resulted in reduced total numbers of lung-infiltrating immune cells (Fig. 6m), primarily through decreased numbers of TR-CD4 and TR-CD8 T cells (Extended Fig. 9k-l). While the phenotypic distribution of remaining TR T-cell populations was largely unchanged, both CD4 and CD8 IV compartments showed an increased representation of naive T cells with a concurrent reduction in activated and chronically activated/exhaustion-associated effector states (Fig. 6n-o). Despite no resulting change in AT2 cell numbers, LTβR-Fc treatment substantially blunted key age-associated transcriptional changes in AT2 cells, including IFNα/γ and IL-6/JAK/STAT3 signaling and stress programs such as “DNA Repair” and “Reactive Oxygen Species” (Fig. 6p). In parallel, treatment restored several pathways involved in AT2 maintenance and epithelial identity, including WNT/β-catenin and Hedgehog signaling (Fig. 6q).

Taken together, these findings reveal a context-dependent, potentially dose-sensitive role of LTβR signaling in the aging lung. While sustained/hyper LTβR activation is associated with inflammatory and stress-related remodeling of AT2 cells and suppression of pathways involved in AT2 maintenance, complete AT2-specific receptor deletion disrupts translational, metabolic and mitochondrial programs. In contrast, pharmacologic inhibition of the LTα1β2–LTβR communication axis attenuates age-associated inflammatory signaling, while restoring critical developmental and homeostatic pathways. These divergent outcomes suggest that the effects of LTβR signaling may depend on the context and extent of pathway modulation, thus highlighting the potential importance of maintaining an appropriate level of signaling for AT2 cell homeostasis.

## Discussion

In this study, we report a multi-modal characterization of the transcriptional and immunophenotypic landscape of the aged murine lung, establishing a molecular and cellular framework linking immune-system aging to the age-associated decline of alveolar type 2 (AT2) progenitor cells. We identify parenchymal immune-cell infiltration culminating in the formation of organized T-cell-rich tertiary lymphoid structures (TLS) as prominent characteristics of chronological lung aging. In the absence of overt injury or infection, these features likely contribute to a pro-inflammatory, IFNγ-activated transcriptional state of the lung parenchyma, including alveolar epithelial, endothelial and stromal cells.

Until recently, lymphoid neogenesis and TLS formation in adult non-lymphoid tissues has been studied predominantly in disease contexts. In many solid tumors, including colorectal cancer^159,160^, renal cell carcinoma^161–163^ and esophageal squamous cell carcinoma^164–166^, TLS presence is generally associated with favorable prognoses. In contrast, TLS formation in autoimmune diseases, such as systemic lupus erythematosus^167,168^, rheumatoid arthritis^169–172^, and multiple sclerosis^173–176^ is frequently associated with greater disease severity. More recently, *de novo* TLS formation has been documented in aged, but not young, animals^177,178^ and in experimental models of tissue injury, including smoke exposure or respiratory infection^46,179,180^, acute renal injury^181^, and liver disease^178^. These observations raise the possibility that immune aging predisposes tissues to ectopic lymphoid organization. Although local immune aggregates can facilitate rapid, site-specific adaptive responses to recurring pathogenic challenges, their composition and function may differ substantially between injury and unchallenged chronological aging.

While distinguishing the effects of immune-cell infiltration from TLS formation remains technically challenging, recent single-cell transcriptomic studies have provided extensive documentation of changes in cellular composition and gene expression across multiple aging tissues, including the lung^26,182–186^. Our integrated transcriptional and immunophenotypic analyses extend these observations by distinguishing intravascular (IV-CD45^+^) from tissue-infiltrating (TR-CD45^+^) immune populations, enabling precise assessment of immune-cell interactions with discrete cell types of the lung parenchyma. We demonstrate that immune cells within the aged lung vasculature are not simply passive components of the circulation, as aged capillary endothelial cells exhibit increased expression of chemoattractants and cell-surface proteins involved in leukocyte tethering, rolling, and recruitment. Enrichment of the major histocompatibility complex (MHC) class I and II interactions further implicates enhanced communication between the aging endothelium and both CD4 and CD8 T cells. Similar communication has recently been reported in aging adipose tissue, raising the possibility that age-associated interactions between endothelial cells and T lymphocytes contribute to vascular inflammation across multiple tissues^187^. Thus, the aged pulmonary vasculature may actively recruit and consequently shape the local accumulation of immune populations, resulting in tissue inflammation.

Although IFN signaling is an essential defense mechanism^188–192^, its persistent baseline activation in the absence of infection is a recognized feature of “inflammaging”, implicated in impaired tissue homeostasis and regeneration^193–196^. Here, we identify T cells as the predominant expanded immune population in the aged lung, and a key source of IFNγ under pathogen-free conditions. In addition to their enrichment within age-associated TLS/iBALT aggregates, CD4 and CD8 T cells establish direct contact with individual AT2 cells in the gas-exchange region. These immune populations are therefore uniquely positioned to influence the alveolar epithelium both through direct cell-cell interactions - potentially involving integrin mediated adhesion pathways such as LFA-1 and VLA-4 - and soluble mediators, including IFNγ, Granzyme K and CCL5. Intriguingly, our ligand-receptor analysis identified the interaction between T-cell-derived CCL5 and AT2-expressed Syndecan-1/4 (SDC1/4); notably, SDC1 is elevated in murine models of bleomycin-induced lung fibrosis and in patients with idiopathic pulmonary fibrosis (IPF), where its expression correlates with fibrotic burden^101,102,197^. These studies also implicated SDC1 in compromised AT2 self-renewal capacity and senescence-associated secretory phenotype (SASP) signaling, promoting the production of profibrotic mediators that recruit and activate lung fibroblasts^10,101,102^. Consistent with this hypothesis, and the previously proposed role of fibroblasts in orchestrating the pro-inflammatory microenvironment in the aged lung^198^, we identified extensive putative interactions between IFN-activated fibroblasts and infiltrating immune cells (Extended Data Fig. 5), underscoring the need to further define the role of the AT2-niche. Together, these findings suggest a potential link between age-associated T-cell accumulation, epithelial inflammation and pathways implicated in pulmonary fibrosis, warranting further investigation into their mechanistic relationship and potential avenues for therapeutic targeting.

TLS are generally considered local immune “hubs” that facilitate rapid coordinated adaptive immune responses at sites of inflammation or recurrent pathogenic challenge^33,180,199–202^. However, our characterization of aged lung-infiltrating T cells reveals a distinct immune landscape that is not simply reflective of systemic immune aging; we identify local enrichment of clonally expanded IFNγ-expressing *Gzmk*^+^ CD8 T cells with innate-like/T-vm features, and prominent Tfh contribution to organization of TLS follicles rich in IFNγ-producing Th1 and Th17-polarized CD4 T cells. Rather than indicating enhanced protective immune memory, the accumulation of these clonally restricted populations in the unchallenged aged lung raises the possibility of a restricted adaptive repertoire and reduced capacity to respond to future antigenic challenges. This interpretation is consistent with established features of adaptive immune aging, including impaired generation of effective memory responses, as illustrated by increased susceptibility to (re-)infection and diminished vaccine efficacy in individuals over 65 years of age^203–205^. In alignment with this phenomenon, we observed age-associated TCR repertoire constriction and clonal expansion among lung-infiltrating T cells, suggesting that chronic accumulation of restricted T-cell clones with age may limit the diversity of the local adaptive immune compartment.

Importantly, our findings implicate these age-associated CD4 and CD8 T-cell populations in the functional decline of the alveolar epithelial compartment. We propose that persistent exposure to T cell-derived IFNγ and other secreted inflammatory mediators contributes to the altered transcriptional identity of aged AT2 cells, characterized by an activated inflammatory state accompanied by metabolic dysregulation, cellular stress, and suppression of pathways associated with epithelial progenitor maintenance. Together, these changes coincide with a reduction in the AT2-cell reservoir in both mice and humans, suggesting that chronic immune-epithelial crosstalk may contribute to progressive loss of alveolar progenitor cells during aging.

Finally, our study identifies a nuanced role for lymphotoxin-β signaling in AT2 cell biology. Although genetic AT2-specific deletion of *Ltbr* attenuates several age-associated inflammatory pathways, it also results in broad suppression of translational, metabolic and mitochondrial programs, suggesting that basal LTβR-signaling may contribute to AT2 cellular homeostasis. Conversely, chronic activation of the LTα1β2–LTβR signaling axis during chronological aging, potentially driven by the accumulation of *Lt*α/*b*-expressing lymphocytes, is associated with suppression of developmental pathways implicated in AT2 progenitor maintenance, including WNT/β-catenin and Hedgehog signaling. These findings are particularly relevant given recent reports of increased lymphotoxin-β signaling in patients with IPF^179^, and its proposed involvement in inflammation and tissue remodeling in chronic obstructive pulmonary disease (COPD)^179,206,207^.

Our intervention studies further distinguish the individual contributions of discrete T-cell populations and LTβR-signaling hyperactivation to AT2 aging phenotypes. CD4 T cell depletion predominantly attenuated IFNα- and IFNγ-associated responses, whereas CD8 depletion exerted broader effects on age-associated inflammatory, stress, and homeostatic programs, including restoration of WNT/β-catenin signaling. Pharmacological inhibition of the LTα1β2–LTβR axis similarly mitigated inflammatory and stress-associated pathways, with selective restoration of epithelial homeostasis programs. Together, these findings suggest that age-associated T-cell accumulation and dysregulated lymphotoxin-β signaling contribute, via partially distinct yet potentially interconnected mechanisms, to the transcriptional deterioration of the AT2 compartment.

In summary, our findings identify age-associated tissue-infiltrating T lymphocytes and dysregulated lymphotoxin-β signaling as important contributors to alveolar epithelial cell aging. The persistent accumulation of clonally expanded follicular Tfh cells and IFNγ-producing T cells, together with hyperactivated lymphotoxin-β signaling, establishes an inflammatory immune–epithelial communication environment resulting in AT2-cell loss through suppression of progenitor-maintenance pathways. Modulating these interactions, particularly via targeted intervention in the LTα1β2–LTβR axis, may offer a therapeutic strategy to attenuate age-associated alveolar epithelial inflammation, preserve homeostasis and stimulate repair, with potential implications for maintaining lung resilience in older individuals.

## Supporting information

Methods_scRNA-Seq analysis

## Author contributions

A.A.W and A.G. conceived the project and wrote the manuscript. A.A.W. performed all experiments and analyses, with contributions from other authors as indicated below. J.B. performed scRNA-seq data analyses and contributed to data interpretation. A.L.L. supported all *in vivo* studies, performed microscopy imaging and image analysis, and figure preparation for imaging-based experiments. Q. X. performed all bulk RNA-Sequencing data analysis and corresponding figure generation. J.A.P. performed TCR-Seq analysis, figure generation and data interpretation. T.C. supported bulk and single-cell RNA-sequencing data analysis. K.H. optimized tissue-clearing and IF staining of whole lung lobes and performed light-sheet microscopy. E.M. performed scRNA-Seq sample processing, library generation and sequencing. KM.L supported A.L.L. with FACS sorting. T.A.N contributed to the design and interpretation of spectral-FC assays. C.K. and D.G.H contributed to study design. All authors read and approved the final manuscript.

## Acknowledgements

We greatly appreciate the support by Calico’s Research Physiology and Preclinical Imaging groups, and the Laboratory Animal Resources team throughout this study. We appreciate assistance with scRNA-seq analysis from Nimrod Rubinstein. We thank Joe Arron, Fiona Harding and Maria Pokrovskii for helpful discussions and comments on the manuscript. We thank all members of Calico’s Tissue Homeostasis group for project feedback and support.

Tissue clearing and staining of whole left lobes isolated from young (4 months) and aged (21 months) BL/6J animals was performed by Eric Blaes (Translucence Biosystems, Irvine, CA).

## Competing interests

This research was funded by Calico Life Sciences LLC, South San Francisco, CA, where all authors were employed at the time of this study. The authors declare no other competing interests.

## Materials and methods

### Mice

Wild-type C57BL/6J (strain 000664) female mice were purchased from The Jackson Laboratory at the age of 3 months (Young) and 18-19 months (Aged). *Sftpc*-CreERT2;R26-LSL-Cas9-EGFP were generated at The Jackson Laboratory by crossing strain 028054 and strain 026175. All animals were acclimated for 4 weeks prior to experimental procedures. Animals were housed in the animal facility at Calico Life Sciences LLC approved by the Institutional Animal Care and Use Committee (IACUC). All in vivo experiments were approved by the Institutional Animal Care and Use Committee (IACUC) and performed in accordance with AAALAC guidelines under IACUC protocols C-38-2024 and C-48-2025. Mice received drinking water and chow *ad libitum* and were housed under standard 12-hr light-cycle conditions.

### Immunofluorescence staining

Immunostaining was performed as previously described^61^. Briefly, mice were perfused with Ca^2+^- and Mg^2+^-free phosphate-buffered saline pH 7.4 (PBS, Corning) via the right ventricle and lungs were inflated with 2% low melting point agarose (ThermoFisher, 16500100). Lung tissue was fixed in 4% PFA (Electron Microscopy Sciences, Cat. no. 15714) for 4-5 hours at 4°C. 350 μm sections were cut from left or right cranial lobes using a vibratome (Leica Biosystems). Sections were blocked in 5% goat serum, 0.5% Triton X-100 and 3% BSA in PBS for 2 hours at room temperature and incubated in primary antibodies diluted in blocking solution for 72 hours at 4°C (all primary antibody information is provided in **Table 1**). Sections were subsequently washed in 0.1% Tween-20/PBS three times for 1 hr and incubated in secondary antibodies conjugated to fluorescent dyes (diluted in blocking solution) for 2 nights at 4°C (all secondary antibody information is provided in **Table 1**). To visualize elastin fibers, iFluor 790 hydrazide (AAT Bioquest, 1364; 1:400) was added along with secondary antibodies. Afterwards, sections were washed in 0.1% Tween-20/PBS, stained with DAPI (4′,6-diamidino-2-phenylindole dihydrochloride, ThermoFisher, D1306; reconstituted in PBS, used at 2 μg/mL) for 30 minutes to visualize the nuclei, and post-fixed with 4% PFA for 1 hour at 4°C. Sections were dehydrated with increasing concentrations of methanol and cleared in 1:2 benzyl alcohol:benzyl benzoate (BABB; Sigma, Cat. # 402834 and B6630, respectively) for confocal imaging.

**Table 1.**

| *Immunofluorescence Staining: Primary Antibodies* |  |  |  |
|---|---|---|---|
| Rat anti-CD45-AF488 | StemCell Technologies | 60030AD | 1:200 |
| Rat anti-CD3-AFluor 594 | BioLegend | 100240 | 1:100 |
| Rat anti-CD21/35 | BioLegend | 123424 | 1:100 |
| Rabbit anti-Sftpc | Millipore | AB3786 | 1:500 |
| Rat anti-CD45 | Sigma Aldrich | MABF1466 | 1:300 |
| Rat CD45-AF647 | BioLegend | 103123 | 1:500 |
| Rat anti-ICAM2 | ThermoFisher | 16-1021-85 | 1:250 |
| *Immunofluorescence Staining: Secondary Antibodies* |  |  |  |
| Donkey anti-rabbit-AF488 | ThermoFisher | A21206 | 1:500 |
| Goat anti-rat-AF568 | ThermoFisher | A11077 | 1:500 |
| Hydrazide iFluor-790 | AAT Bioquest | #1364 | 1:500 |
| *Single molecule RNA in situ probes* |  |  |  |
| Mm-Sftpc | ACD | 314101 | - |
| Mm-Ptprc-C2 | ACD | 318651-C2 | 1:50 |
| Mm-Gzmk-C4 | ACD | 865391-C4 | 1:50 |
| Mm-Npnt | ACD | 316771 | - |
| Mm-Cd4-C2 | ACD | 406841-C2 | 1:50 |
| Mm-Foxp3-C3 | ACD | 432611-C3 | 1:50 |
| Mm-Cd8a-C2 | ACD | 401681-C2 | 1:50 |
| Mm-Pdcd1-C3 | ACD | 416781-C3 | 1:50 |
| Mm-Cd3e-C3 | ACD | 314721-C3 | 1:50 |
| Mm-CD79a-C2 | ACD | 460181-C2 | 1:50 |
| Mm-Ncr1 | ACD | 501721 | - |
| Mm-C1qa-C3 | ACD | 441221-C3 | 1:50 |
| Mm-Cd209a-C2 | ACD | 480311-C2 | 1:50 |
| Mm-Il6 | ACD | 315891 | - |
| Mm-Il1rl1-C3 | ACD | 440661-C3 | 1:50 |
| Mm-Mmrn1 | ACD | 869641 | - |
| Mm-Cxcl13-C2 | ACD | 406311-C2 | 1:50 |
| Mm-F13a1-C2 | ACD | 521721-C2 | 1:50 |
| Mm-S100a8-C3 | ACD | 478511-C3 | 1:50 |
| Mm-Cd300e | ACD | 897521 | - |
| Mm-Ltbr | ACD | 401021 | - |
| Mm-Ccl19-C2 | ACD | 432881-C2 | 1:50 |
| Mm-Ccl21b-C3 | ACD | 582851-C3 | 1:50 |
| Mm-Xcr1-C3 | ACD | 562371-C3 | 1:50 |
| Mm-Cacnb3 | ACD | 874801 | - |
| Mm-Ltb-C3 | ACD | 315681-C3 | 1:50 |
| Mm-Ccr7 | ACD | 432871 | - |
| Mm-Cxcl12 | ACD | 422711-C2 | 1:50 |

### Tissue Clearing and Fluorescent Immunolabeling

Young mice were 4 months, and aged mice were 20 months old. Lungs were harvested as described above, washed three times (1 hour per wash) in 1X phosphate-buffered saline (PBS) before processing with a modified AdipoClear protocol^208^. Unless specified otherwise, all incubation and washing steps were performed on an orbital rocker at room temperature for 1 hour. Lungs were dehydrated through a graded methanol series (20%, 40%, 60%, 80%, and 100% v/v) diluted in B1N buffer (0.3M glycine, 0.1% Triton X-100, 0.01% sodium azide). The tissues were then incubated in 100% dichloromethane (DCM) for 1 hour, followed by an overnight incubation in fresh 100% DCM. The following day, lungs were incubated in fresh 100% DCM for 2 hours, washed twice in 100% methanol, and incubated overnight at 4°C in a fresh bleaching solution consisting of 5% hydrogen peroxide in methanol. Following bleaching, the lungs were stepwise rehydrated into B1N buffer using a decreasing methanol gradient (60%, 40%, 20%, and 0% v/v). Samples were permeabilized twice in PTxwH (0.1% Triton X-100, 0.05% Tween-20, 2µg/mL heparin, 0.01% sodium azide in 1 X PBS) supplemented with 5% dimethyl sulfoxide (DMSO) and 0.3M glycine to make PTxwH Permeabilization buffer. The tissues were then washed three times in PTxwH buffer prior to primary antibody incubation.

Immunolabeling was performed in wildDISCO immunolabeling buffer (3% normal donkey serum (Abcam, cat. no. ab7475), 10% CHAPS, 2% Triton X-100, 10% DMSO, 1% glycine, and 1% heptakis(2,6-di-O-methyl)-β-cyclodextrin (Fisher Scientific, Cat. # ICN15732005) in 1XPBS)^209^. Lungs were incubated with gentle agitation at 4°C for 7 days with the following fluorophore-conjugated primary antibodies and dye: rat anti-CD45-Alexa Fluor 488, rat anti-CD3-Alexa Fluor 594, rat anti-CD21/CD35-Alexa Fluor 647, and hydrazide-Alexa Fluor 790 (1:100 dilution of a 0.5mg/mL stock solution); see Supplementary Table 1. Following primary antibody incubation, lungs were washed in PTxwH buffer sequentially for 1 hour, 2 hours, 4 hours, and overnight. The next day, tissues were washed in 1XPBS for 5 min, 10 min, and 30 min. For final clearing, lungs were dehydrated through a graded methanol-water series (25%, 50%, and 75%), followed by three washes in 100%. Samples were washed three times in 100% DCM before being transferred to ethyl cinnamate (ECi; Sigma, 112372) and incubated overnight. Tissues were transferred to fresh ECi the following morning for 2 hours prior to imaging.

### Light-sheet imaging

Cleared lungs were imaged using an UltraMicroscope Blaze light-sheet microscope (Miltenyi Biotec) equipped with a 4X objective (MI PLAN, NA = 0.35) in LightSpeed and Fast Tiling modes. Images from Fig. 1a and Extended Data Fig. 1 were imaged with a 1.67X post-magnification, 0.089 sheet NA, 50% sheet width, 2.5µm Z-step, and a 40pix overlap between tiles. Images from Figure 1 were imaged with a 0.6X post-magnification, 0.05 sheet NA, 50% sheet width, 3.5µm Z-step, and a 9% tile overlap. Image stitching and file conversion to Imaris file format was performed using MACS iQ View software (Miltenyi Biotec, version 1.2.4). Images were generated with Imaris (Oxford Instruments, version 10.2.0).

### RNA single molecule *in situ* hybridization (smFISH)

Perfused and inflated mouse lungs, as described above, were fixed in 10% neutral buffered formalin for 24 hrs at room temperature, washed briefly in PBS, then transferred to 70% ethanol prior to paraffin embedding and production of 5 µm sections. Single molecule RNA *in situ* hybridization was performed using the RNAscope Multiplex Fluorescent Reagent Kit v2 Assay and RNAscope 4-Plex Ancillary Kit for Multiplex Fluorescent v2 (ACD, Cat no. 323110 and 323120, respectively) following manufacturer’s instructions. Detection was performed using Opal dyes 520, 570, 620 and 690 (Akoya Biosciences). Imaging was performed on a Stellaris 8 system (Leica; as above) using a 20x or 40x oil objective. Where necessary, deconvolution was performed in the LAS X software (Leica). RNAscope probes are listed in **Table 1**.

### Confocal imaging and image processing

Images were acquired using an upright Stellaris 8 confocal laser scanning microscope (Leica) using 10x air or 20x oil objectives. Fiji image processing software (v1.54p) and Adobe Photoshop were used to adjust image brightness and contrast, and maximum intensity projections were generated from z-stacks. For RNA *in situ* hybridization images deconvolution between channels was performed, when necessary, in the LAS X software (Leica). For three-dimensional images, Imaris software (Oxford Instruments, v10.2) was used to produce 3D surface rendering of endothelial, immune, and AT2 cells based on immunostaining of ICAM2, CD45, and SP-C, respectively. For whole cleared lobe images, Imaris was also used for the generation of two-dimension maximum intensity projections. Where applicable, Fiji was used with a 2.0 px radius median filter to reduce noise in the whole cleared lobe images.

### *In vivo* Reagent Administration

Where relevant, 3 minutes prior to whole-body PBS perfusion and lung harvest, circulating CD45^+^ immune cells were labelled *in vivo* by retro-orbital administration of 3 µg of anti-CD45 Alexa Fluor 488-conjugated antibody (ThermoFisher Scientific, Cat. # 53-0451-82) in 100 µl PBS to animals under Isoflurane-induced anesthesia.

The recombinant murine Lymphotoxin beta receptor-decoy antibody (mLTbR-hFc) was purchased from BPS Bioscience (San Diego, CA, Cat. #. 71122), diluted in sterile saline to a working concentration of 0.6 mg/ml, and administered at a dose of 3 mg/kg by intraperitoneal injection (IP) once a week for 5 weeks. Human IgG1 was used as the isotype control. The pharmacokinetic (Pk) for mLTbR-hFc was performed by Meadowhawk Biolabs, Inc. (Hayward, CA, USA). Briefly, a single dose of reagent was administered by intraperitoneal (IP) injection at a dose of 3mg/kg. Whole blood was collected 0.25, 1, 4, 8, 24, 48, 96, 168 and 240 hrs post administration by sublingual puncture, mixed with 100 µL K_2_EDTA and centrifuged at 3,500 rpm for 10 mins at 5°C. 40uL of plasma was transferred into Protein Low-Binding plates and stored at −70^°^C.

The following depleting antibodies and corresponding isotype controls were purchased from BioXCell Inc. (NH, USA), diluted in sterile saline to a working concentration of 1 mg/ml, and administered at a dose of 5 mg/kg by IP twice per week for 5 weeks: InVivoPlus anti-mouse CD4 (clone Gk1.5, rat IgG2b,*κ*; Cat. # BP0003-1) and InVivoPlus anti-keyhole limpet hemocyanin (clone LTF-2, rat IgG2b,*κ*; Cat. # BP0090); InVivoMab anti-mouse CD8β (clone Lyt3.2, rat IgG1,*κ*; Cat. # BE0223) and InVivoMab anti-horseradish peroxidase (clone HRPN, rat IgG1,*κ*; Cat. # BE0088).

The expression of Cas9 was induced in 11-month-old *Sftpc*-CreERT2;R26-LSL-Cas9-eGFP mice by intraperitoneal injection of Tamoxifen (Sigma-Aldrich, Cat. # T5648), dosed at 2 x 200mg/kg 10-11 days prior to AAV6.2ff-gRNA-LTbR administration (see below).

### Genetic deletion of the Lymphotoxinβ-Receptor in AT2 epithelial cells

For *in vivo* gene editing, a three-guide Gene Knockout Kit targeting the Lymphotoxin beta receptor was purchased from EditCo, with the following guide sequences: gRNA_1 GAAUGAGGCAGGGUCAGCUC; gRNA_2 CCUCACCAGCUGGGGCUGAG; gRNA_3 UGGCCCCCAGGCCAGGCCGC. Guides were cloned into the ssAAV.CAG.mCherry.WPREs.SV40pA construct and packaged into AAV6.2FF (PackGene). Control AAV6.2FF (ssAAV.CMV.eGFP.WPREs.SV40pA) was purchased off the shelf (PackGene). 11-month-old *Sftpc*-CreERT2;R26-LSL-Cas9-eGFP female mice received 100 µl of adenovirus (1E+13GC/mL) intratracheally under deep anesthesia. Animals were allowed to age for 10 months prior to analysis at 21-months of age. See **Fig. 6**.

### Lung-tissue enzymatic dissociation and preparation of single-cell suspensions

Mouse lungs were gently perfused via the right ventricle with 20 mL PBS and inflated with 1.5 mL of enzyme mix consisting of Dispase II (5 U/ml, StemCell Technologies, Cat. # 07913) and DNase I (100 U/ml, Sigma, Cat. # D5025), tied off at the trachea with surgical suture and excised. Individual lobes were separated and further incubated in 0.5 mL enzyme mix for 30 min on an end-to-end rotator at room temperature. Lobes were transferred into gentleMACS C tubes (Miltenyi Biotec, Cat. # 130-093-237) and finely minced into pieces smaller than “rice grains” in size using fine surgical scissors. 7.5 mL of DMEM (Corning) supplemented with 10% FBS (Gibco), 15 mM HEPES (Gibco), 2.5 U/mL Dispase II and 10 U/mL DNase I was added to the gMACS tubes and the suspension was run on the “lung_02_01” setting of the GentleMACS Dissociator (Miltenyi Biotec). Lung suspensions were placed on a rocker at room temperature for an additional 15 mins. Dispase II activity was inactivated by addition of 6.5 mL of ice-cold “inactivation media” (DMEM, 10% FBS, 15 mM HEPES, 1 mM EDTA). Cell suspensions were passed through a 70 µm cell strainer, washed with an additional 6 mL of “inactivation media” and placed on ice prior to centrifugation at 300 *g* for 10 min at 4°C. Red blood cell lysis was performed by resuspending the cell pellet in 2 mL ACK Lysis Buffer (Quality Biological, Cat. # 118-156-101) for 1 min, followed by the addition of 5 x excess volume of FACS buffer (PBS, 2% BSA, 1mM HEPES, 1mM EDTA), and centrifuged as above. Cell pellets were resuspended in 450 uL of FACS buffer and further processed, as described below.

### Flow Cytometry immunophenotyping and quantification

Cell pellets of total enzymatically dissociated lungs, following RBC lysis, were resuspended in 450 uL (as described above); 50 uL was used per immunostaining panel for immunophenotypic characterization and quantification. The total required single-cell suspension (e.g. 3 panels x 50 uL/panel = 150 uL) was brought to a final volume of 1 mL with FACS buffer; 1 uL of Live/Dead Fixable Blue dye (ThermoFisherScientific, Cat. # L23105) was added, cells were gently vortexed. Following a 30 min incubation at room temperature (protected from light), cells were spun down, resuspended in FACS buffer at a volume of 100 uL per immunostaining panel, and transferred to a 96-well V-bottom plate (100 uL per well). Antibody cocktails were made up in 50 uL Brilliant Stain buffer per sample (BD Biosciences, Cat. # 563794); 50 uL of antibody cocktail/stain was added to 100 uL of cell suspensions, mixed gently, and incubated for 1 hr at 4^°^C in the dark. Cells were spun down at 300 x g for 10 mins, the supernatant was discarded, and cells were washed in 200 uL FACS buffer prior to downstream processing. For live cell quantification, cells were resuspended in 200 uL FACS buffer and analyzed on a Cytek Aurora spectral flow cytometer, with records of cell number of interest/volume analyzed used for absolute cell quantification, i.e.

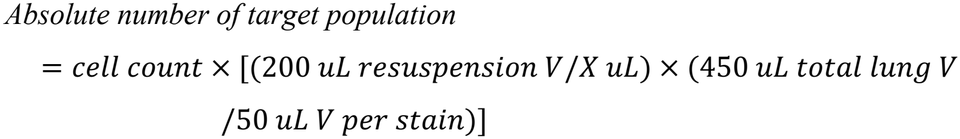

Where relevant, intracellular/intranuclear staining was performed using the Foxp3/Transcription Factor Staining Buffer Set (ThermoFisher Scientific, Cat. # 00-5523-00) following the manufacturer’s recommendations. Resuspension and subsequent quantification of populations of interest was performed as above. Remaining ⅔ of the cell suspension (approx. 300 uL) was processed for fluorescence activated cell sorting (FACS) for bulk RNA-Sequencing, as described below.

### FACS sorting of non-immune (CD45^−^) cells for bulk RNA-Sequencing

To perform fluorescence activated cell sorting of lung structural cells (CD45^−^), single-cell suspensions of dissociated lung tissue were depleted of CD45^+^ immune cells using the EasySep Mouse CD45 Positive Selection Kit (Stem Cell Technologies, Cat. # 18945) following manufacturer’s instructions. The resulting non-immune cell fraction was labelled with lineage-specific antibodies for 25 minutes on ice in the dark: EpCAM-APC/Fire750 (BioLegend, Cat. # 118230) and MHC-II-SparkUV387 (BioLegend, Cat. # 107670) for AT2 epithelial cells, CD31-BV650 (BD, Cat. # 740476) for endothelial cells, and CD140a(Pdgfra)-PE (Invitrogen, Cat. # 12-1401-81) for total fibroblasts. Cells were washed, resuspended in FACS buffer and counterstained with DAPI (4’,6-diamidino-2-phenylindole, dilactate; ThermoFisher Scientific, Cat. # D3571) for dead-cell exclusion. Populations of interest were sorted on a BD FACSAria Fusion sorter using a 100 µm nozzle and a flow rate of < 2000 events/sec. Gating strategies are provided in **Extended Data Fig. 4e**. Approx. 100,000 cells per population were collected in 1.5 ml LoBind Protein Eppendorf tubes containing 350 uL cold FACS buffer, pelleted at 300 x *g* for 10 min, and stored at −20^°^C in 350 µl RLT Plus Buffer (Qiagen, Cat. # 1053393) supplemented with 1% ꞵ-mercaptoethanol prior to RNA isolation.

### Bulk RNA-sequencing: Library preparation and sequencing

Sorted cell lysates were stored at −80 °C prior to RNA extraction and library preparation for within 1 month. Bulk RNA-seq was performed by Admera Health (South Plainfield, New Jersey). Total RNA was extracted and purified using the RNeasy Plus Micro kit (Qiagen Cat. # 74034) according to the manufacturer’s protocol. Quality and quantity of RNA were assessed on a High sensitivity TapeStation (Agilent) and Infinite F Nano+ 200 Pro Tecan® (Tecan, Switzerland) respectively, and samples with an RNA integrity number (RIN) > 7 were used for subsequent library preparation. The SMART-Seq v4 Ultra Low Input RNA Kit with tagmentation (Takara Bio) was used to generate cDNA and libraries according to the manufacturer’s instructions. Indexed libraries were pooled and sequenced on the Illumina NovaSeq X Plus platform with a read length of 2 x 150bp. Raw sequencing reads were demultiplexed with bcl2fastq.

### Bulk RNA-sequencing: Data analysis

FASTQ files were aligned to the mouse genome (mm10) and sorted by genomic location using STAR (v.2.5.3). Sorted BAM files were counted and mapped to each gene using HTSeq-Count (v.0.11.3, https://github.com/simon-anders/htseq).

Differential expression analysis for pairwise experimental comparisons was performed using the pydeseq2 package. Gene Set Enrichment Analysis (GSEA) was subsequently performed on pre-ranked gene lists using the gseapy package (prerank). For each comparison, genes were ranked in descending order according to their DESeq2 Wald test statistic. Pathway enrichment was evaluated with 1,000 permutations against the MSigDB Hallmark 2020 collection.

### Single-cell RNA Sequencing

Four young (4 months) and four aged (20 months) female BL/6J animals received 3 µg of anti-CD45-AF488 antibody by retroorbital injection to label circulating immune cells (referenced as “IV-CD45” in the manuscript). See **Fig. 1b** for experimental design. Single-cell suspensions of enzymatically dissociated lung tissue (as described above) were stained with anti-CD45-AF647 (BioLegend, Cat. # 103123) for 1 hr on ice, washed and resuspended in 1 mL FACS buffer supplemented with DAPI (4’,6-diamidino-2-phenylindole, dilactate; ThermoFisher Scientific, Cat. # D3571) for dead-cell exclusion. 100,000 cells were sorted per population of interest for single-cell RNA Sequencing: IV-CD45 = CD45-AF488^+^/CD45-AF647^+^; TR-CD45 = CD45-AF488^−^/CD45-AF647^+^; non-CD45 = CD45-AF488^−^/CD45-AF647^−^ (see **Fig. 1b**). Cell concentration and viability were assessed using the NucleoCounter NC-3000 (ChemoMetec, Allerød, Denmark). Single-cell suspensions were loaded onto the Next GEM Chip K and processed on the Chromium Controller (10x Genomics, Pleasanton, CA) using the Chromium Next GEM Single Cell 5’ Gel Bead Kit v2, targeting 10,000 cells per sample. All thermal cycling was performed on a C1000 Touch Thermal Cycler with a 96 Deep Well Reaction Module (Bio-Rad Laboratories, Hercules, CA). cDNA was amplified for 13 cycles, and three library types were generated per sample following the Chromium Next GEM Single Cell 5’ v2 user guide. Amplified cDNA and final libraries were assessed on a Bioanalyzer 2100 (Agilent Technologies, Santa Clara, CA) using a High Sensitivity DNA chip. Libraries were pooled and sequenced on the NovaSeq 6000 (Illumina, San Diego, CA). BCL files were converted to FASTQ files using bcl2fastq (Illumina). FASTQ files were processed using Cell Ranger v7.0.0 (10x Genomics); gene expression libraries were analyzed with cellranger count and V(D)J libraries with cellranger vdj, using the pre-built GRCm38 (mm10) references provided by 10x Genomics.

The complete pipeline for scRNA-Seq analysis is provided in **Supplementary Methods** (Wendorff_2026_scRNASeq_Supplementary Methods).

### Single-cell TCR-seq data processing and clonal analysis

Single-cell TCR sequences were obtained using the 10x Genomics Chromium Single Cell V(D)J Enrichment Kit. Raw sequencing reads were processed with Cell Ranger VDJ v7.0.0 (10x Genomics) against the GRCm38 reference to generate filtered contig annotations for each sample. Contigs were retained if they were annotated as productive, full-length, high-confidence, and assigned to a cell barcode passing Cell Ranger’s cell-calling algorithm (is_cell=True). Only contigs corresponding to TRA (TCRα) or TRB (TCRβ) chains were retained for downstream analysis.

Each cell was classified based on its captured TCR chains. Cells with only TCRα or only TCRβ chains detected were excluded from downstream clonotype analysis. Cells with multiple β chains or more than two α chains were flagged as multi-chain and excluded. Subsequent analyses were restricted to cells with paired TCR chains (TCRαβ or TCRααβ; n = 15,507 cells).

TCR clonotypes were defined by identical CDR3 amino acid sequences and shared V and J gene usage for both α and β chains. Clones were defined per mouse to enable within-animal comparisons of TCR clonal sharing between intravascular (IV) and tissue-resident (TR) compartments. Clones were categorized by size within each sample: singleton (1 cell), small (2-5 cells), medium (6-10 cells), large (11-20 cells), and hyperexpanded (>20 cells).

To assess the distribution of T cell states per clone and enable subtype-specific clonality analyses for CD4^+^ and CD8^+^ T cell subsets, cell type annotations based on scRNA-seq expression profiles were mapped to TCR clonotypes by matching sample identity and cell barcode, yielding 13,864 (89.4%) cells with matched cell type annotations.

Clonal expansion and inequality per sample and T cell subtype were quantified using the Gini index, where 0 indicates a perfectly even repertoire (all clones equal size) and 1 indicates maximal inequality (one dominant clone). Differences in Gini index between young (n = 4 mice) and old (n = 4 mice) groups were assessed using the two-sided Mann-Whitney U test, computed separately for IV and TR compartments.

---

**Extended Data Fig. 1.**
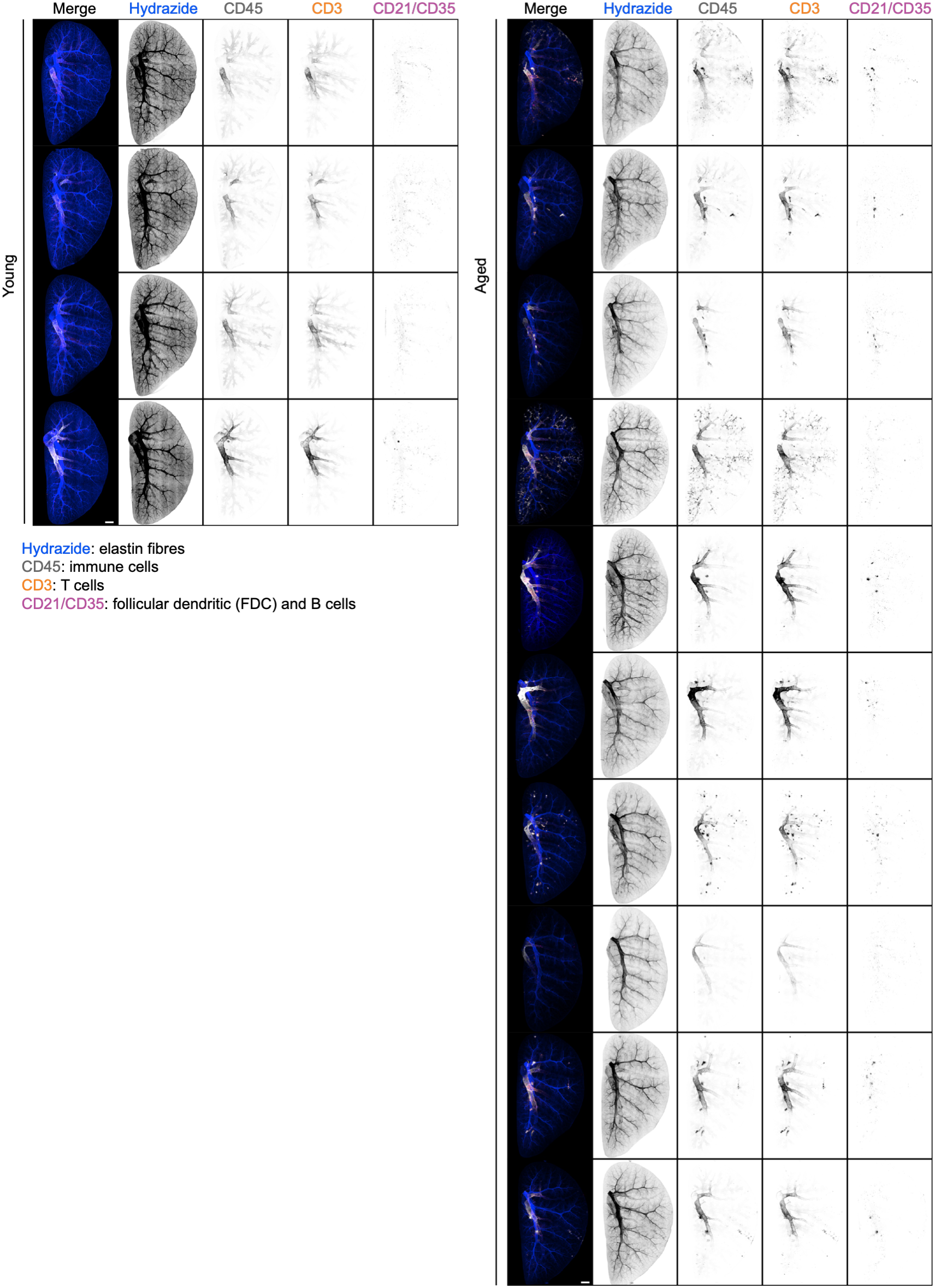
Whole-mount imaging of immune aggregates in the aging mouse lung. (Supplementary to Fig. 1) Whole-mount immunostaining of left lung lobes showing CD45 (white; immune cells), CD3 (orange; T cells), CD21/CD35 (magenta; B cells and follicular dendritic cells) and hydrazide dye (blue; elastin/extracellular matrix). For each block the merged image is shown in the first column and the individual channels next to it. Individual channels are displayed as inverted greyscale. Each row is one animal; *n* = 4 young (4 months) and *n* = 10 aged (20 months) in total.

**Extended Data Fig. 2.**
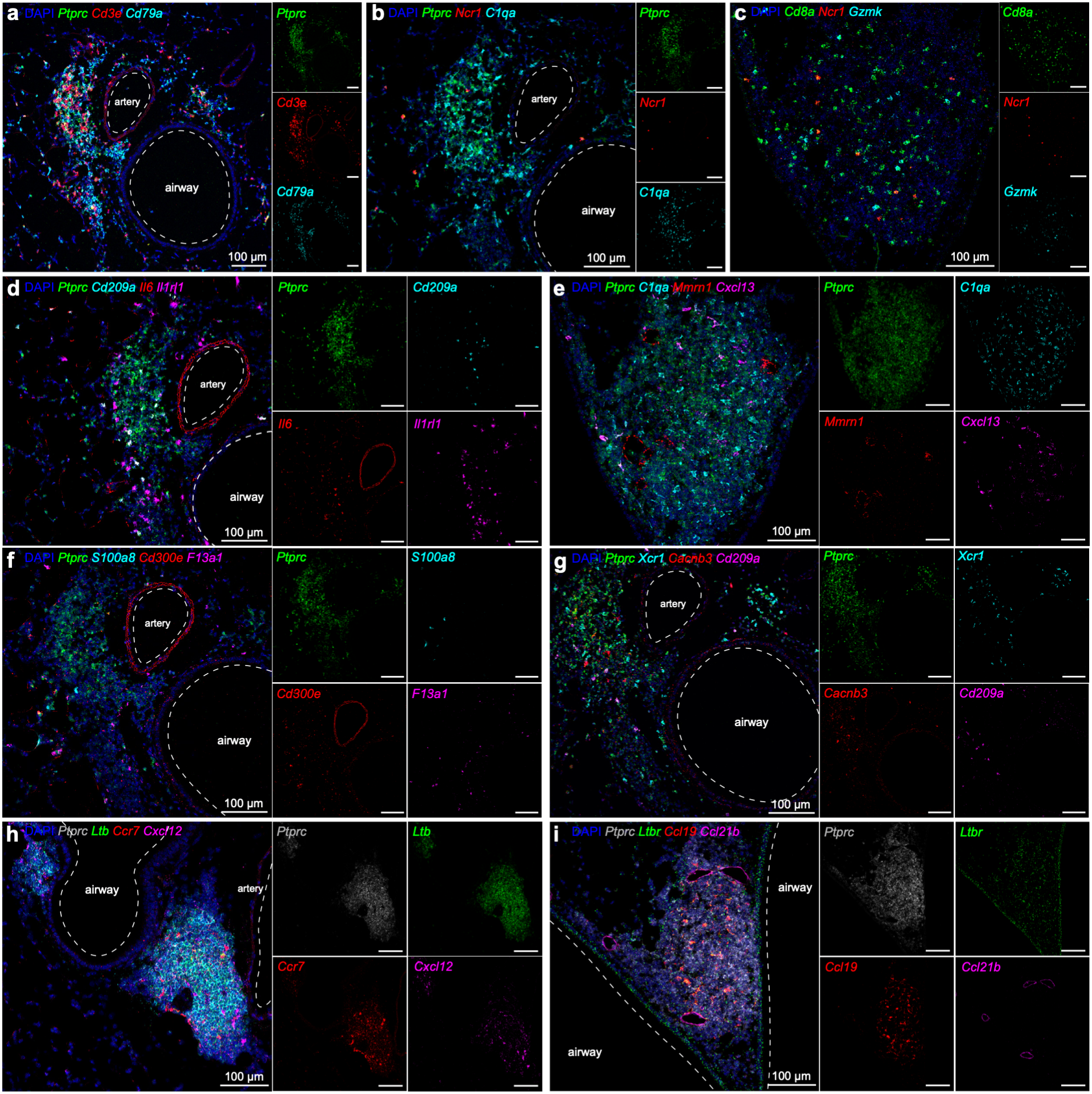
Compositional characterization of immune aggregates in aged lung using multiplex smFISH. (Supplementary to Fig. 1) Multiplex smFISH on 5 µm FFPE sections of aged mouse lung. Each panel shows the merged image alongside the individual channels. DAPI (blue) marks nuclei throughout; dashed outlines indicate airways and arteries, where labelled. Scale bars = 100 µm throughout. **(a)** *Ptprc/Cd45* (pan-immune; green), *Cd3e* (T cells; red) and *Cd79a* (B cells; cyan). **(b)** *Ptprc/Cd45* (pan-immune; green), *Ncr1* (NK cells; red) and *C1qa* (interstitial macrophages; cyan). **(c)** *Cd8a* (CD8 T cells; green), *Ncr1* (NK cells; red) and *Gzmk (*cytotoxic Granzyme K lymphocytes; cyan). **(d)** *Ptprc/Cd45* (pan-immune; green), *Cd209a* (cDC2 dendritic cells; cyan), *Il6* (basophils; red) and *Il1rl1* (ILC2 > basophils; magenta). **(e)** *Ptprc/Cd45* (pan-immune; green), *C1qa* (interstitial macrophages; cyan), *Mmrn1* (lymphatic endothelium; red) and *Cxcl13* (interstitial macrophage-expressed B-cell chemoattractant; magenta). **(f)** *Ptprc/Cd45* (pan-immune; green), *S100a8* (neutrophils; cyan), *Cd300e* (Mo-Mφ; red) and *F13a1* (resident inflammatory monocytes; magenta). **(g)** *Ptprc/Cd45* (pan-immune; green), *Xcr1* (cDC1; cyan), *Cacnb3* (migratory DCs; red) and *Cd209a* (cDC2 dendritic cells; magenta). **(h)** *Ptprc/Cd45* (pan-immune; grey), *Ltb* (lymphotoxin beta/TNF superfamily member 3; green), *Ccr7* (lymphocyte homing, receptor for Ccl19/Ccl21; red) and *Cxcl12* (SDF-1/stromal cell-derived chemokine; artery, Adv. fibroblasts; magenta). **(i)** *Ptprc/Cd45* (pan-immune; grey), *Ltbr* (Lymphotoxinβ receptor; green), lymphoid-organizing chemokines *Ccl19* (high endothelial venules - HEVs; red) and *Ccl21b* (lymphatics; magenta).

**Extended Data Fig. 3.**
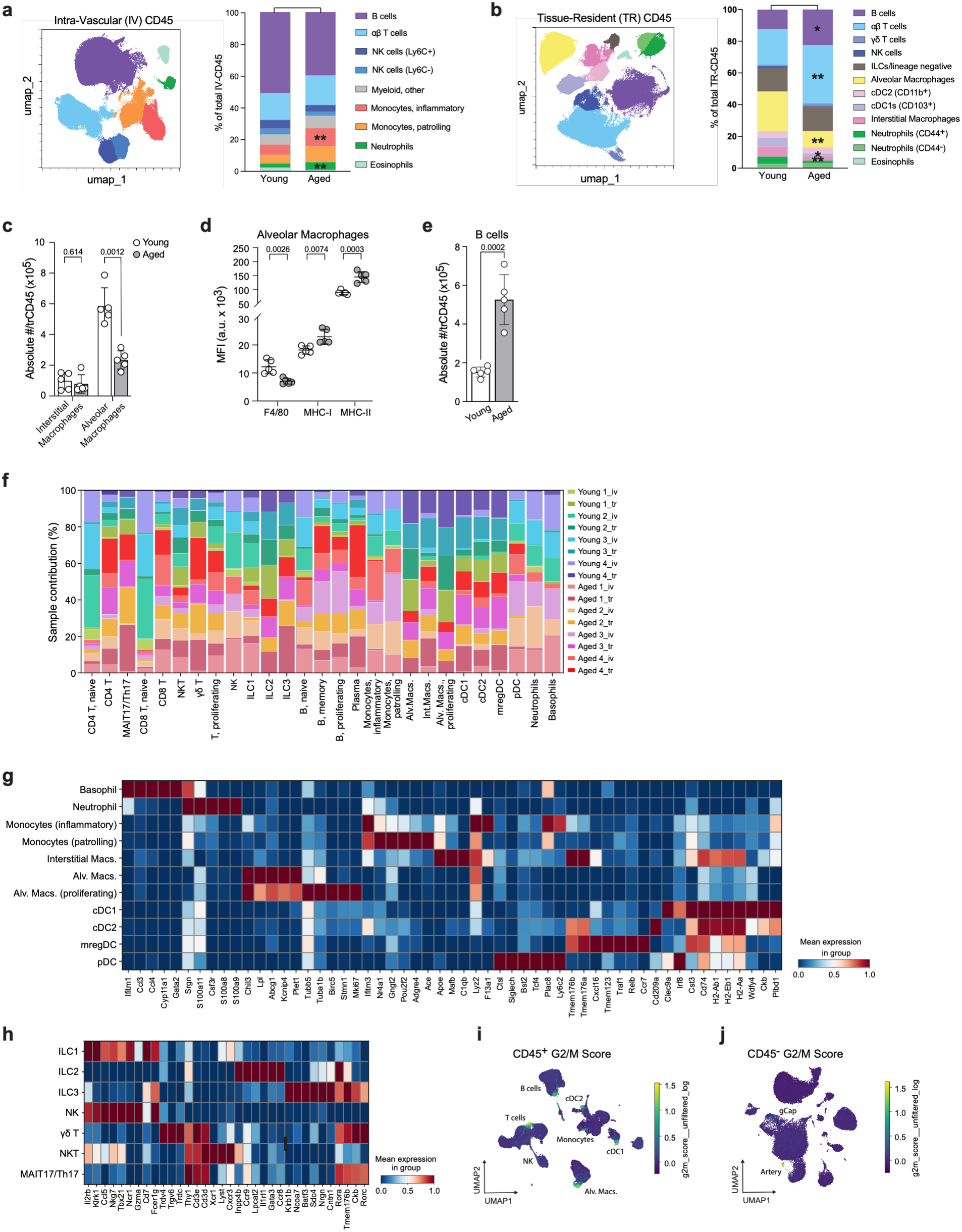
Overview of age-associated compositional shifts in the CD45+ compartment; myeloid and lymphoid lineage annotations in scRNA-seq. (Supplementary to Figs. 1 and 2) **(a,b)** Flow cytometry overview of CD45⁺ lineage composition. **(a)** UMAP embedding of key lineages intravascular (IV) CD45⁺ cells (left) and the corresponding relative contribution as a percentage of total IV-CD45⁺ cells in young and aged mice (right). **(b)** as in **(a)** for tissue-resident (TR) CD45⁺ cells. *N* = 5 animals per age group. *P* = Student’s *t* -test, unpaired, two-tailed, where *P* ≤ 0.05,* *P* ≤ 0.005 and** *P* ≤ 0.0005. **(c)** Absolute numbers of interstitial (CD11b^+^ CD11c^−^ Siglec-F^−^ CD64^+^ CD24^−^) and alveolar (CD11b^+^ CD11c^+^ Siglec-F^+^ CD64^+^) macrophages within the TR-CD45⁺ compartment in young (open) and aged (grey) mice. Each symbol is one mouse; mean ± s.d is plotted. *N* = 5 animals per group. *P* = Student’s *t* -test, unpaired, two-tailed. **(d)** Surface levels of F4/80, MHC-I and MHC-II protein on alveolar macrophages, quantified by flow cytometry, plotted as median fluorescence intensity (MFI). *n* = 5 per group; *P* = Student’s *t* - test, unpaired, two-tailed. **(e)** Absolute number of total B cells (CD19^+^ B220^+^) within the TR-CD45⁺ compartment in young (open) and aged (grey) mice. Each symbol is one mouse; the bar plot shows mean ± s.d. *N* = 5 animals per group. *P* = Student’s *t* -test, unpaired, two-tailed. **(f)** Relative contribution of each individual sample (young 1–4 and aged 1–4; IV and TR) to every annotated CD45⁺ immune-cell population. **(g)** Mean scaled expression of marker genes defining the myeloid cell annotations. See Fig. 1d. **(h)** Mean scaled expression of marker genes defining the innate lymphoid cell annotations. See Fig. 1d. **(i,j)** G2/M cell-cycle score projected onto the **(i)** CD45⁺ and **(j)** CD45⁻ UMAP embeddings, confirming that proliferating cells are confined to the expected populations.

**Extended Data Fig. 4.**
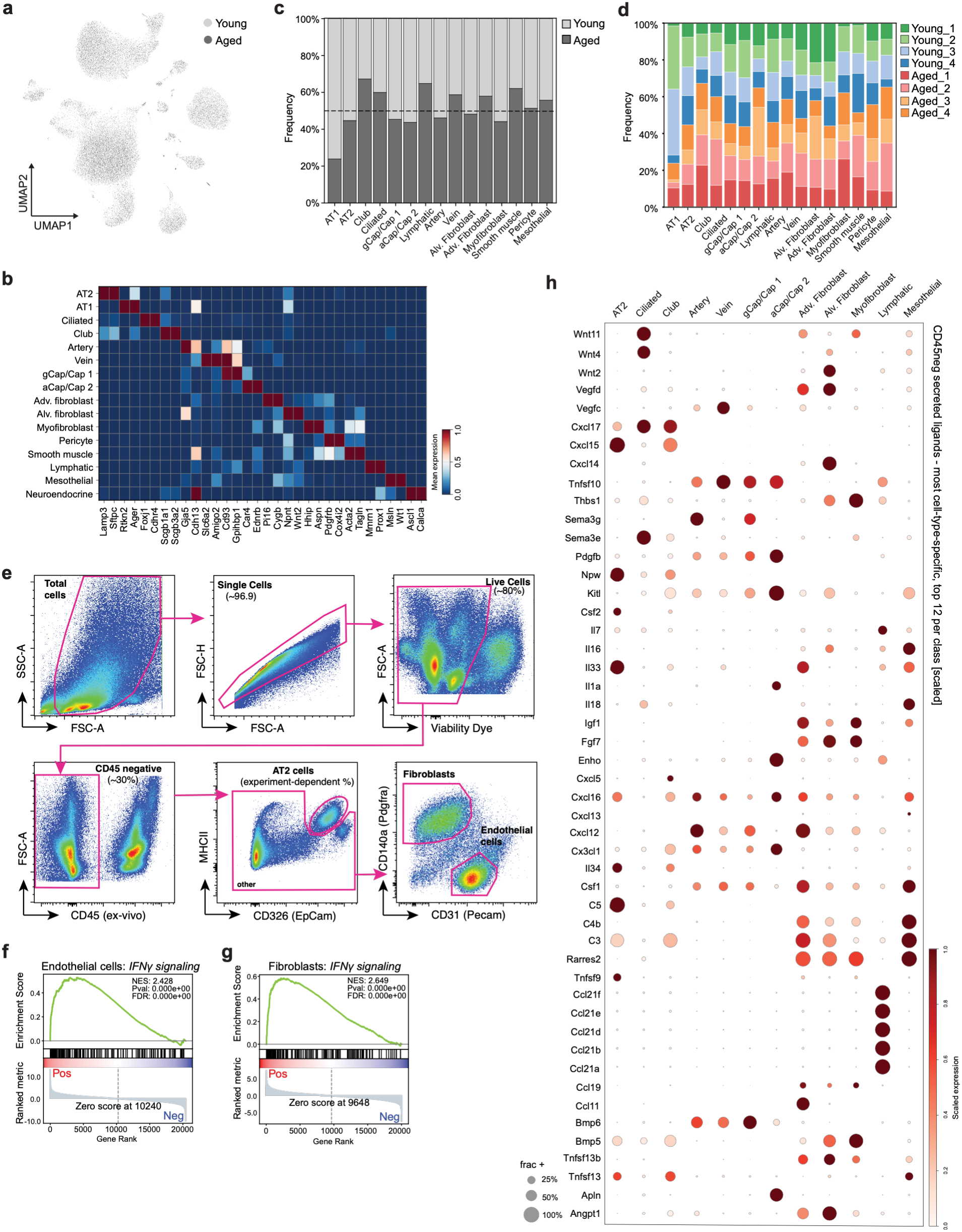
Annotation and quality control of the CD45⁻ lung cell atlas and cell-type-specific ligand expression. (Supplementary to Fig. 2) **(a)** UMAP integrated embedding of 42,064 total CD45⁻ lung cells (non-immune) derived from young (light grey) and aged (dark grey) mice profiled by scRNA-seq; *n* = 8 merged (4 mice per age group). See Fig. 1c. **(b)** Mean scaled expression of top lineage marker genes per population, used to assign the 16 CD45⁻ annotations. Colour = mean expression scaled 0–1 per gene. **(c)** scRNA-seq relative contribution of *n* = 4 combined samples per age group (young = light grey; and aged = dark grey) to each CD45⁻ annotated population, as in **(b)**, as a percentage of total cells/population. **(d)** Relative contribution of each individual animal (Young 1–4, Aged 1–4) to each annotated CD45⁻ population. *n* = 4 young and 4 aged mice. **(c,d)** Only cell types with at least 10 cells in every mouse are shown; the neuroendocrine lineage did not meet this criterion and is excluded. **(e)** Flow cytometry gating strategy for isolation of CD45⁻ lung populations for bulk-RNASequencing. Sequential gates: total cells (FSC-A/SSC-A) → single cells (FSC-A/FSC-H) → live cells (viability dye exclusion) → CD45⁻ (*ex vivo* CD45) → AT2 cells (MHC-II⁺ CD326/EpCAM⁺). The CD326/EpCam⁻ fraction was further resolved into fibroblasts (CD140a/PDGFRα⁺) and endothelial cells (CD31/PECAM⁺). Representative FACS plots are shown with rough sequential population frequencies. **(f,g)** GSEA running-enrichment plots for Hallmark Interferon gamma signaling (IFNγ) in sorted aged versus young **(f)** endothelial cells, and **(g)** fibroblasts. Both nominal P and FDR fall below the permutation floor (*P* < 1 × 10^−4^). **(h)** Dot plot of 49 secreted ligands (rows) across 12 x CD45^−^ populations (columns); 41,725 cells from 8 mice (4 young, 4 aged), ages pooled. Dot size = fraction of cells with detectable expression; color indicates mean normalized expression scaled from 0 to 1 within each row. Columns are restricted to cell types with at least 10 cells in every mouse (AT1, pericytes, neuroendocrine, and smooth muscle did not meet this criterion and are not shown).

**Extended Data Fig. 5.**
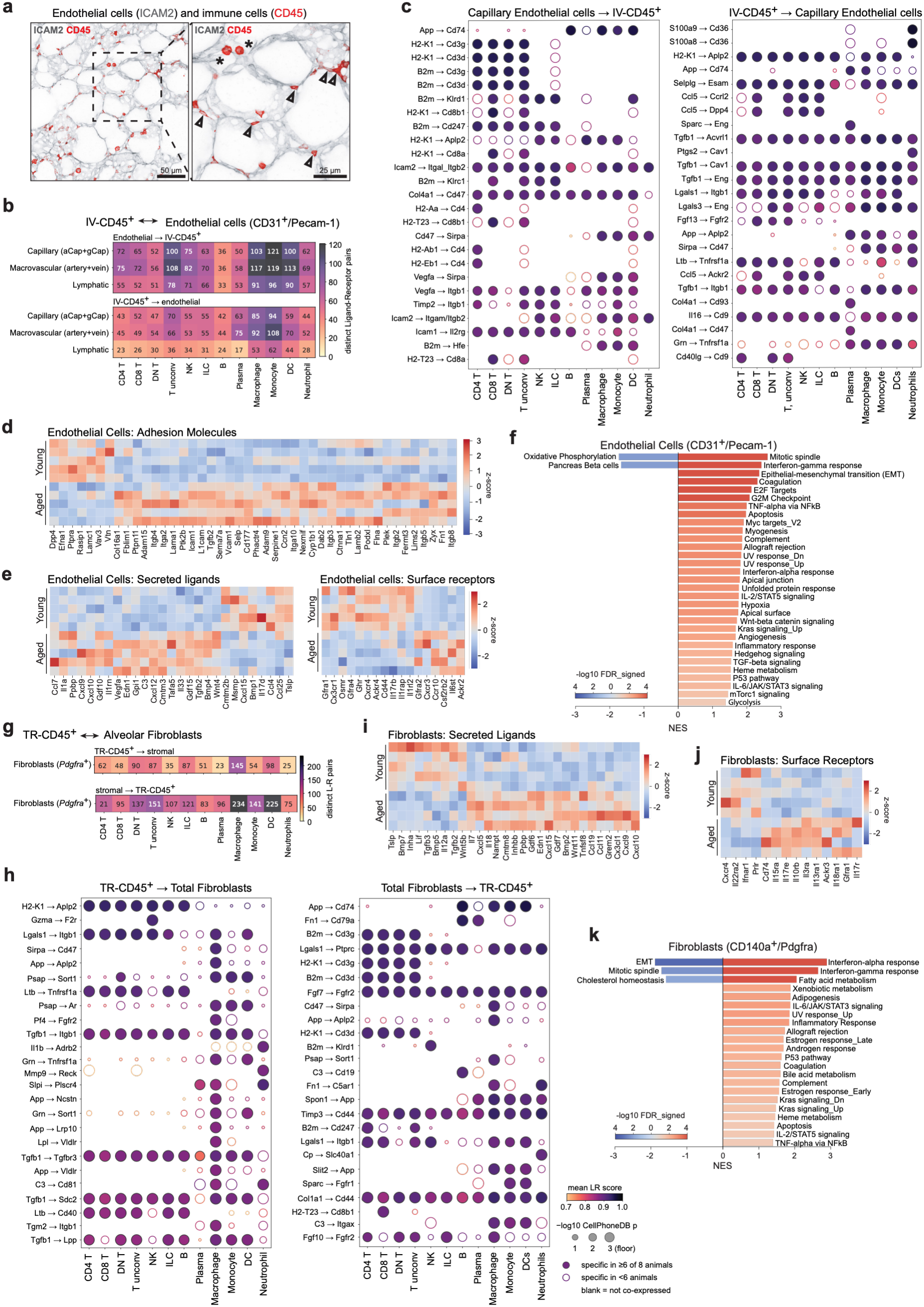
Aged endothelial cells and fibroblasts acquire inflammatory programs and increased predicted interactions with lung-infiltrating immune cells. (Supplementary to Fig. 2.) **(a)** Immunofluorescence of aged mouse lung: 300 µm cleared sections stained for ICAM2 (endothelium, grey) and CD45 (immune cells, red). Boxed region enlarged at right; arrowheads mark CD45^+^ immune cells morphologically adapted to and constrained within the capillary lumen, while asterisks mark large round cells, likely alveolar macrophages, within the alveolar space. Scale bars, 50 µm (left) and 25 µm (right). Representative images are shown. **(b)** Number of distinct ligand–receptor pairs predicted by CellPhoneDB between endothelial subsets - capillary (aCap/Cap2 + gCap/Cap1), macrovascular (artery + vein) and lymphatics (see Extended Data Fig. 4b for cell-type annotations) - and each IV-CD45⁺ immune lineage: endothelial-derived ligands acting on immune receptors (top) and immune-derived ligands acting on endothelial receptors (bottom). **(c)** scRNA-Seq CellPhoneDB-predicted interactions between total capillary endothelial cells (as in **(b)**) and IV-CD45⁺ immune populations: endothelial-derived ligands acting on immune receptors (left) and immune-derived ligands acting on endothelial receptors (right). See Fig. 1b. **(d)** Row-scaled expression (*z*-score; padj < 0.05) of adhesion molecules in endothelial cells (total CD31^+^) sorted from young (4 months) and aged (21 months) mice. *N* = 5 per age group. Refer to Extended Data Fig. 4e for sorting strategy. **(e)** As in **(d)** for endothelial-secreted ligands (left) and endothelial-cell surface receptors (right). **(f)** GSEA of Hallmark pathways in sorted aged versus young endothelial cells (CD31⁺/PECAM-1⁺), as in **(d)**. Bar length = NES; colour = −log₁₀(signed FDR). **(g)** Number of distinct ligand–receptor pairs predicted between total fibroblasts and each TR-CD45⁺ immune population, in both directions. **(h)** CellPhoneDB-predicted interactions between TR-CD45⁺ immune populations and total fibroblasts, in both directions. **(i,j)** Row-scaled expression (*z*-score; padj < 0.05) of fibroblast **(i)** surface receptors and **(j)** secreted ligands in cells sorted from young and aged mice. **(k)** GSEA of Hallmark pathways in aged versus young fibroblasts (CD140a⁺/PDGFRα⁺). Bar length = NES; colour = −log₁₀(signed FDR). For **(c)** and **(h)**: filled circles, interaction specific in ≥6 of 8 animals; open circles, specific in <6 of 8; blank, ligand and receptor not co-expressed. Circle size, −log₁₀(CellPhoneDB *P*), floored at 3; colour, mean L–R score.

**Extended Data Fig. 6.**
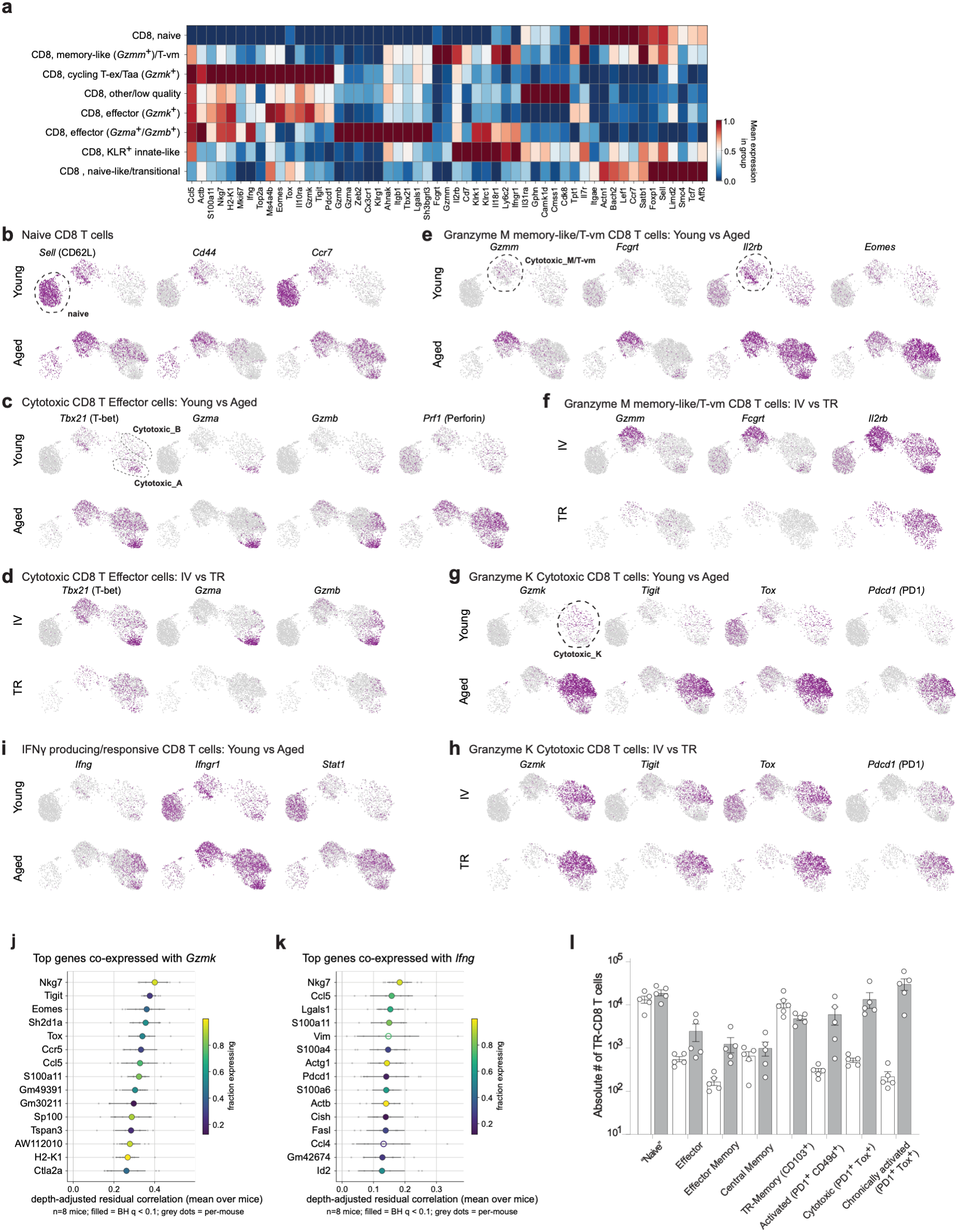
Marker-gene expression and age- and compartment-dependent distribution of lung CD8 T cell states. (Supplementary to Fig. 3.) **(a)** Mean scaled expression of the marker genes defining distinct CD8 T-cell clusters. **(b)** Annotation of naive CD8 T cells: *Sell* (CD62L), *Cd44* and *Ccr7* projected onto the CD8 UMAP in young and aged mice. **(c, d)** Annotation of cytotoxic CD8 T cells: *Tbx21* (T-bet), *Gzma*, *Gzmb* and *Prf1* (Perforin) plotted by **(c)** age and **(d)** compartment (intravascular versus tissue-resident). **(e, f)** Identification of central memory-like (T-CM-like) CD8 T cells: *Gzmm*, *Fcgrt* and *Il2rb* plotted by **(e)** age and **(f)** compartment. **(g, h)** Annotation of age-associated Granzyme K^+^ CD8 T cells: *Gzmk*, *Tigit*, *Tox* and *Pdcd1* (PD1) projected onto the CD8 UMAP by **(g)** age and **(h)** compartment. **(i)** Identification of Type II Interferon (IFNγ)-primed CD8 T cells by projection of *Ifng*, *Ifngr1* and *Stat1* onto the CD8 UMAP in young and aged animals. **(j, k)** Genes most strongly co-expressed with **(j)** *Gzmk* and **(k)** *Ifng* in CD8 T cells. Points = depth-adjusted residual correlation averaged over *n* = 8 mice; per-mouse values (grey dots); Benjamini–Hochberg *q* < 0.1 (filled points); colour, fraction of cells expressing (colour). **(l)** Flow cytometry quantification of absolute TR-CD8 T cell numbers per subset in young (open) and aged animals (grey). Each symbol is one mouse; bars represent mean ± s.d. *n* = 5 animals per age group. *P* = Student’s *t*-test, unpaired, two-tailed.

**Extended Data Fig. 7.**
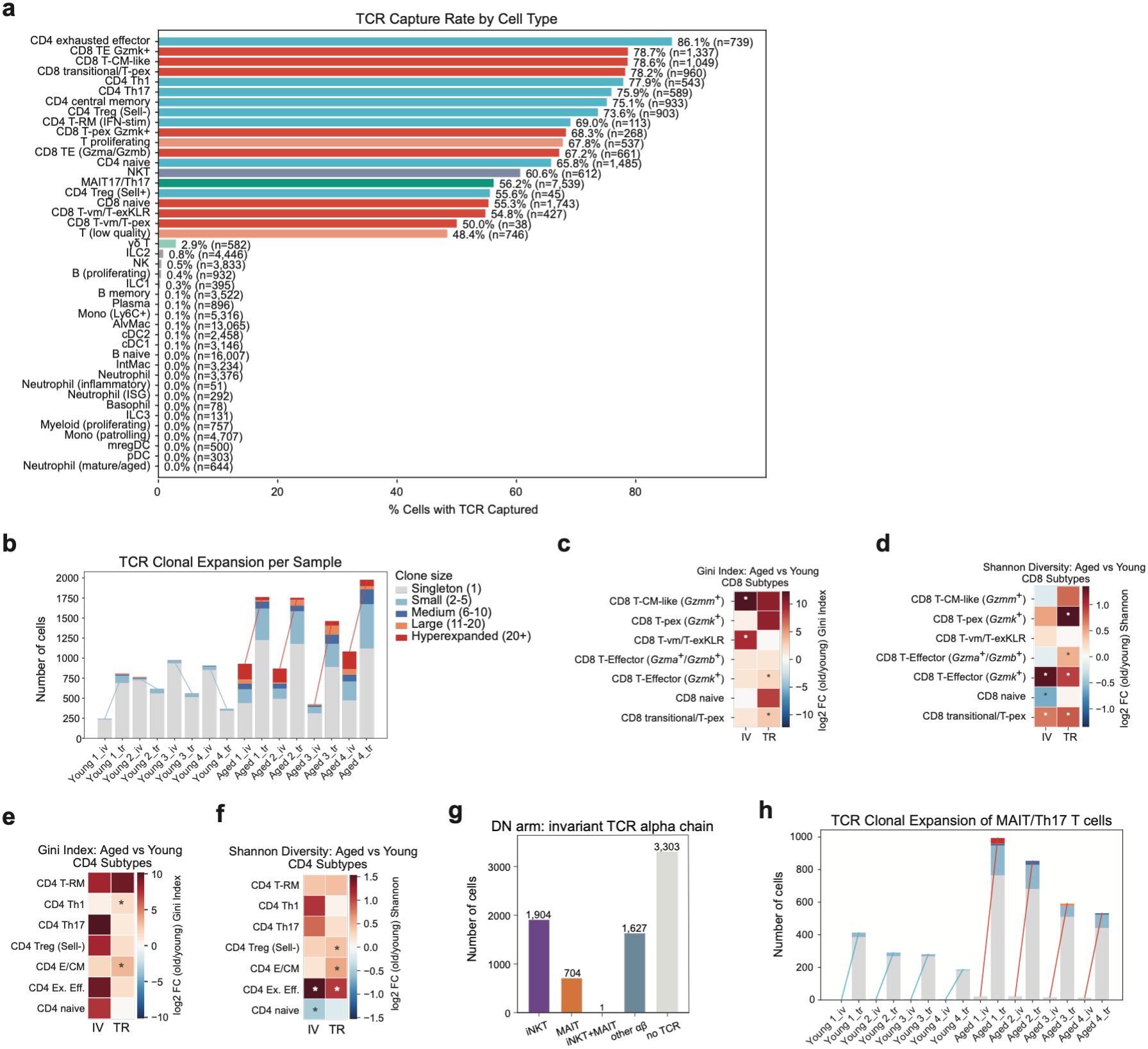
TCR capture, clonal expansion and repertoire diversity across CD4 and CD8 T cell states. (Supplementary to Figs. 3 and 4) **(a)** Assay-specificity control. Proportion of cells with a successfully captured TCR, by annotated cell type; percentage and cell number shown for each population. Data is compiled from *n* = 8 animals, with *n* = 4 per age group, as in Fig. 1b. **(b)** TCR clonal expansion in each animal and compartment: young 1–4 and aged 1–4, separated into IV and TR for each animal. Colour reflects clone size. **(c,d)** Change in CD8 TCR repertoire structure with age, by subtype and compartment: **(c)** Gini index as a measure of clonal expansion, and **(d)** Shannon diversity index, each as log₂ fold change (aged/young). The asterisks represent significance of p < 0.05 using Mann-Whitney U test. **(e,f)** As in **(c,d)** for CD4 subtypes. **(g)** Invariant TCR α-chain usage among double-negative (CD4⁻CD8⁻) T cells. **(h)** TCR clonal expansion among MAIT17/Th17 cells per animal and compartment, as in **(b)**.

**Extended Data Fig. 8.**
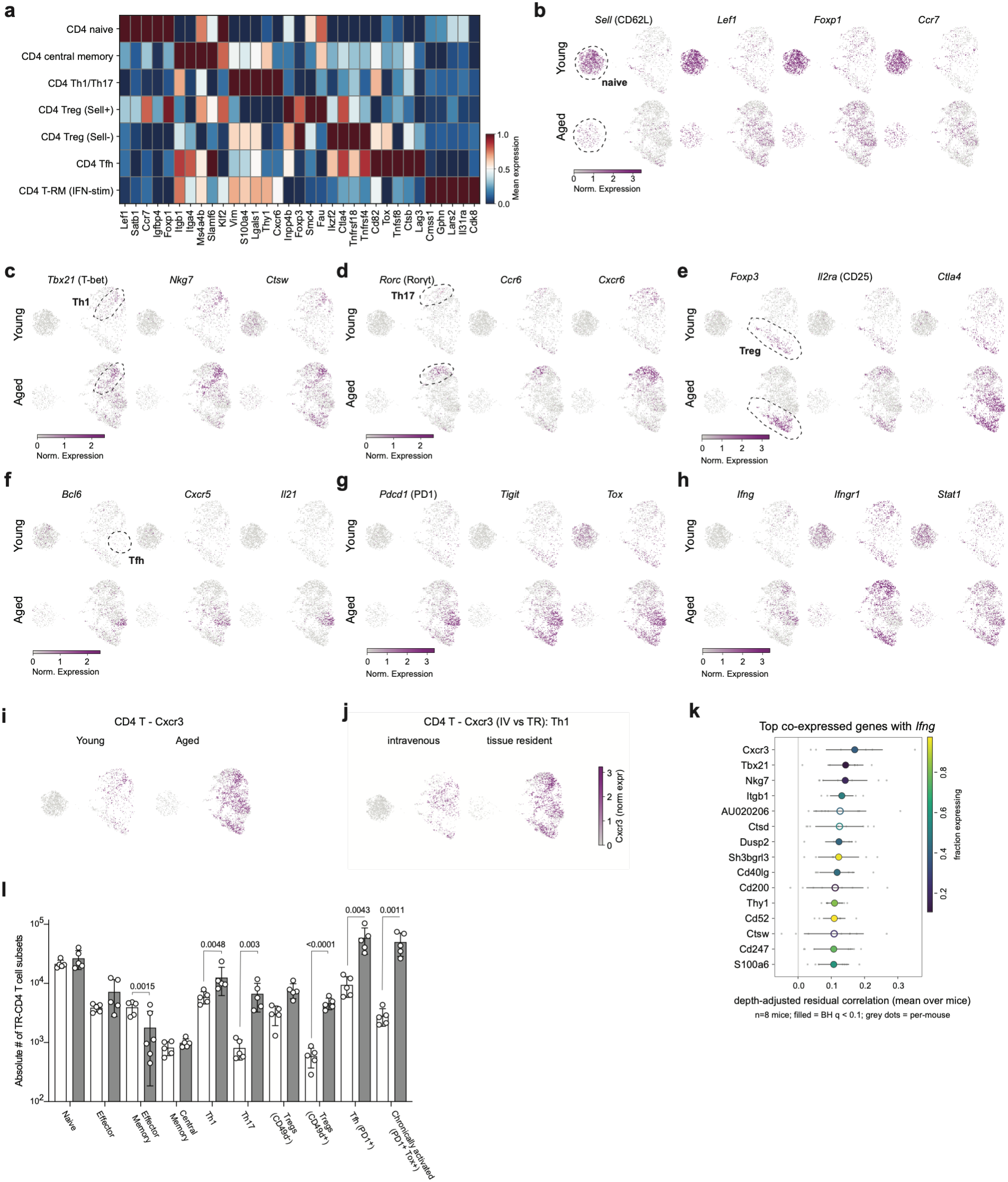
Marker-gene expression and age-dependent phenotypes of lung CD4 T cell states. (Supplementary to Fig. 4) **(a)** Mean scaled expression of the marker genes defining distinct CD4 T-cell clusters in scRNA-seq from young and aged animals. See Fig. 1b for experimental design. **(b)** Annotation of naive CD4 T cells: *Sell* (CD62L), *Lef1*, *Foxp1* and *Ccr7* projected onto the CD4 UMAP in young and aged mice. **(c)** Selected Th1 markers *Tbx21* (T-bet), *Nkg7* and *Ctsw*. **(d)** Selected Th17 markers *Rorc* (RORγt), *Ccr6* and *Cxcr6*. **(e)** Selected Treg markers *Foxp3*, *Il2ra* (CD25) and *Ctla4*. **(f)** Selected Tfh markers *Bcl6*, *Cxcr5* and *Il21*. **(g)** Exhaustion-associated markers *Pdcd1* (PD1), *Tigit* and *Tox*. **(h)** Identification of Type II Interferon (IFNγ)-primed CD4 T cells by projection of *Ifng*, *Ifngr1* and *Stat1* onto the CD4 UMAP in young and aged animals. For **(b)–(h)**: rows correspond to young and aged (*n* = 4 per age group); colour = normalized expression. **(i,j)** Expression of IFNγ-inducible gene Cxcr3 **(j)** in CD4 T cells separated by age and location. *N* = 8 animals. **(k)** Genes most strongly co-expressed with *Ifng* in CD4 T cells. Points = depth-adjusted residual correlation averaged over *n* = 8 mice; per-mouse values (grey dots); Benjamini–Hochberg *q* < 0.1 (filled points); fraction of cells expressing (colour). **(l)** Flow cytometry quantification of absolute TR-CD4 T cell numbers per subset in young (open) and aged animals (grey). Each symbol is one mouse; bars represent mean ± s.d. *n* = 5 animals per age group. *P* = Student’s *t*-test, unpaired, two-tailed.

**Extended Data Fig. 9.**
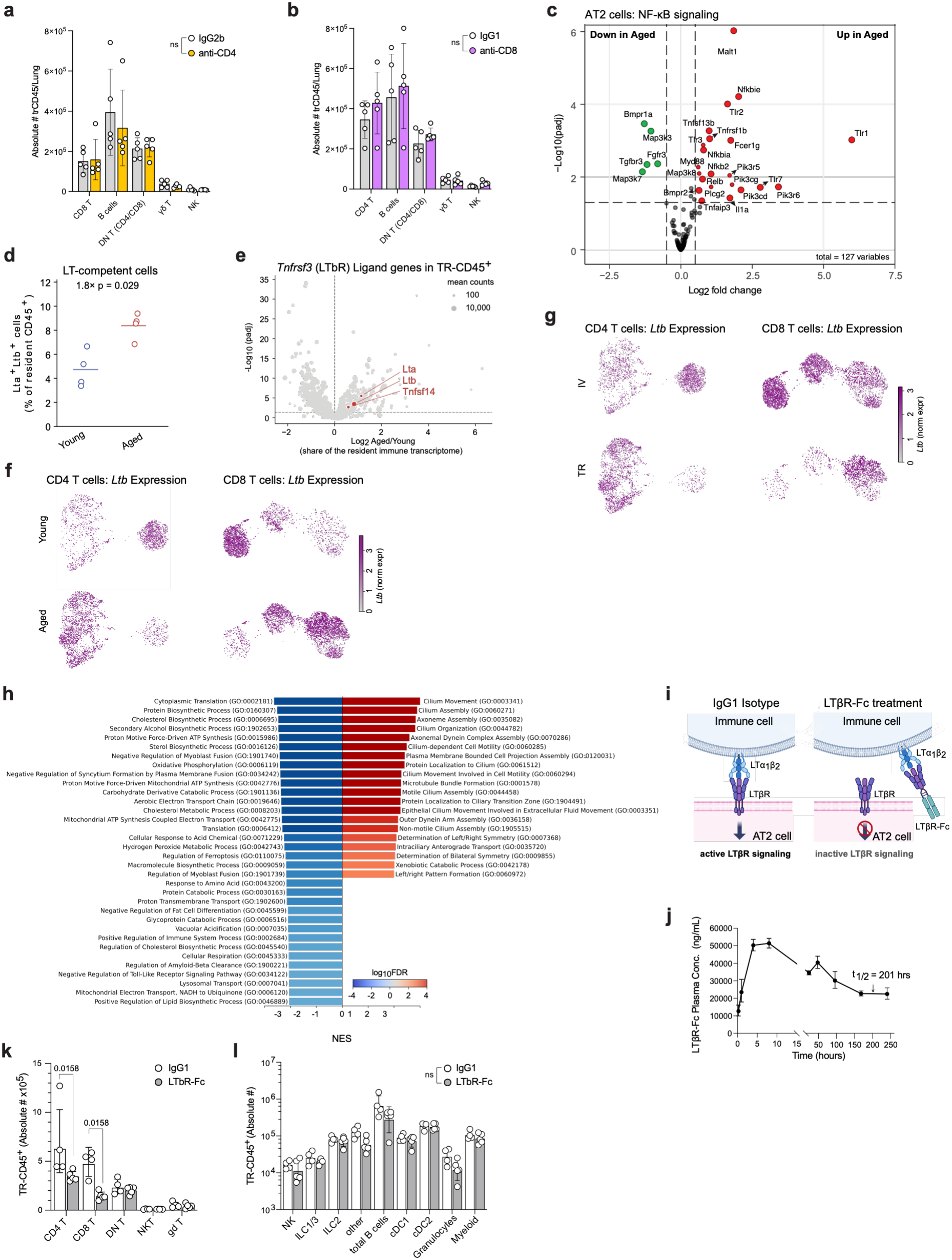
Specificity of T cell depletion, age-associated induction of lymphotoxin signaling, and immune and AT2 consequences of LTβR blockade. (Supplementary to Figs. 5 and 6) **(a,b)** Off-target assessment of T-cell depleting antibodies. Absolute numbers of non-targeted tissue-resident immune populations per lung after **(a)** anti-CD4 versus isotype IgG2b and **(b)** anti-CD8β versus isotype IgG1. Each symbol is one mouse; *n* = 5 animals per group; mean ± s.d. *P* = Student’s *t*-test, unpaired, two-tailed, where *ns* = non-significant (*P* > 0.05). **(c)** Volcano plot of NF-κB signaling pathway genes (127 genes) in AT2 cells, aged versus young. Dashed lines reflect a significance cutoff of -Log_10_(padj) = 1.5 and a fold-change threshold of Log_2_ = 0.5. **(d)** Pseudo-bulk quantification of *Lta*⁺ *Ltb*⁺ (“LT-competent”) expressing cells as a percentage of tissue-resident CD45⁺ cells in scRNA-seq from young and aged mice. Each symbol is one mouse; 1.8-fold increase, *P* = two sided, Mann-Whitney U test. **(e)** Volcano plot of Lymphotoxinβ-receptor (LTbR) ligands *Lta*, *Ltb* and *Tnfsf14* in tissue-resident immune cells, aged versus young, expressed as share of the resident immune transcriptome. Point size scales with log mean normalized count across *n* = 8 animals. Dashed lines mark adjust p = 0.05 and no change. Adjusted p values are Benjamini-Hochberg corrected genomewide. **(f,g)** *Ltb* expression projected onto the CD4 (left) and CD8 (right) T cell UMAPs in young and aged mice in (f), and IV and TR-resident populations in (g). **(h)** Gene Ontology (Biological Process) terms ranked by normalized enrichment score in Lymphotoxinβ-receptor knockout aged AT2 cells vs aged wild-type controls. Bar color reflects padj < 0.05. **(i)** Schematic of LTβR-signaling inhibition in AT2 cells using the LTβR-Fc decoy receptor. **(j)** Pharmacokinetic (Pk) profile of the LTβR-Fc decoy receptor following intraperitoneal administration of a single dose at 3mg/kg. T_1/2_ is incidated. **(k)** Absolute numbers of tissue-resident T and innate-like T populations per lung after LTβR-Fc (*n* = 5) versus isotype IgG1 (*n* = 4). *P* = Student’s *t*-test, unpaired, two-tailed. **(l)** As in **(k)** for NK, ILC, B, dendritic, granulocyte and myeloid populations. *P* = Student’s *t*-test, unpaired, two-tailed, where *ns* = non-significant (*P* > 0.05).

## Notes

### Competing Interest Statement

The authors have declared no competing interest.

