## Supplementary material for "Targeting pro-inflammatory tissue-infiltrating T lymphocytes restores alveolar type 2 cells in the aging lung": Methods_scRNA-Seq analysis

### QUANTIFICATION AND STATISTICAL ANALYSIS

#### Upstream processing workflow

Twenty-four droplet-based single-cell gene-expression libraries were analyzed: sixteen immune (CD45+) libraries, comprising the intravascular (IV) and tissue-resident (TR) fraction of each of eight animals (four young, 4 months; four aged, 20 months), and eight non-immune (CD45−) libraries, one per animal. Because CD45− cells were recovered only from the tissue proper, the non-immune atlas is tissue-resident by construction and carries no IV counterpart.

All alignment, quantification, quality control, integration, clustering, and subclustering steps were executed through an internal WDL-based single-cell workflow system, so that every library was processed with identical software versions and parameters.

#### Read alignment and quantification

Reads were aligned and quantified with STARsolo (STAR v2.7.11a)^1^^,^^2^ against the mouse reference genome GRCm39 with GENCODE M34 gene annotation (57,126 annotated features). Raw, filtered, ambiguous, spliced, and unspliced count matrices were produced per library; the analyses reported here use the gene-level counts.

#### Ambient RNA removal and cell calling

The raw count matrix for each library was processed with CellBender remove-background v0.3.0^3^ at a target false-positive rate of 0.01, to estimate and subtract ambient (cell-free) RNA and to define the set of true cell-containing droplets. Across the 24 libraries CellBender removed 2.3-4.1% of total counts and 1.0-1.2% of counts within cells. The CellBender-filtered matrix was the canonical cell set for all downstream analysis, and CellBender-corrected counts were the input to every count-level model reported below.

#### Doublet detection

Putative doublets were identified using a consensus of two complementary callers, SOLO^4^ and scDblFinder^5^, at an expected doublet rate of 0.06. A per-cell consensus score was computed as the mean of the two methods’ scores, and a cell was labeled a doublet only when both callers agreed (intersection of calls). To guard against over-calling, if the intersection rate exceeded 15% of cells the consensus instead labeled the top 6% of cells ranked by combined score; a concordance below 0.25 between the two callers flagged the sample as degenerate. Consensus doublets were removed during quality control.

#### Quality control

The 24 CellBender-filtered libraries were concatenated on the union of their features, giving 199,404 cells. Low-quality cells were then removed using adaptive thresholds based on the median absolute deviation (MAD) of standard QC metrics, computed across the concatenated dataset. Cells were filtered at ±3 MADs on the number of detected genes, thresholded two-tailed in log space, which resolved to a lower bound of 551 and an upper bound of 6,446 detected genes. Cells flagged as consensus doublets were excluded. 154,353 of 199,404 cells (77.4%) passed and were carried forward.

#### Normalization and feature selection

Two representations of the data were used throughout, and they are kept strictly separate. Clustering and embedding were computed on a variable-gene representation. For the global embedding this was SCTransform residuals: a variance-stabilizing transformation (sctransform::vst v0.4.3^6^^,^^7^, via R) was applied to the raw CellBender-corrected counts, with 3,000 features selected by residual variance. For every subclustering level and for the final re-integration it was log-normalized expression (library-size-normalized to a target sum of 10,000 and log1p-transformed, Scanpy^8^) of the 3,000 genes with the highest variance across the cells of that subset. All reported expression values, marker tests, and gene-level readouts were computed on log-normalized counts over the full gene set rather than a variable-gene subset; count-level models (pseudobulk differential expression, the co-expression residuals) take the raw counts directly. No reported expression value, marker statistic, or differential result therefore depends on the representation used only to define the embedding in which cells are grouped.

#### Dimensionality reduction, batch integration, clustering and embedding

Principal component analysis was computed on the SCTransform residuals with up to 50 components (GPU-accelerated via rapids-singlecell), and the number of components retained was chosen automatically from the scree curve by elbow detection; 30 components were retained for the atlases reported here. Libraries were integrated with Harmony^9^ (scanpy.external.pp.harmony_integrate, maximum 20 iterations), using the library/sample record as the batch covariate, and batch mixing was assessed with the Local Inverse Simpson’s Index (LISI)^9^ before and after integration.

A k-nearest-neighbor graph (k = 30, Euclidean distance) was built on the 30 retained Harmony-corrected components. Cells were clustered with the Leiden algorithm^10^ (scanpy.tl.leiden, resolution 0.8) and visualized in two dimensions with UMAP^11^ (spectral initialization, min_dist = 0.3, spread = 1.0).

#### Cell-cycle scoring

Cell-cycle phase scores were computed with scanpy.tl.score_genes_cell_cycle from the canonical mouse S- and G2/M-phase gene sets^12^, and were used to identify the proliferating clusters reported in Fig. 1e-f and Extended Data Fig. 2c-e.

#### Compartment separation and iterative lineage subclustering

The immune (CD45+) and non-immune (CD45−) compartments were analyzed separately throughout. One low-quality cluster was removed from the 34 clusters of the global embedding, and the remainder were split by library of origin into 102,290 immune cells (16 libraries) and 50,373 non-immune cells (8 libraries).

To resolve substructure compressed at the global level, each major lineage was subclustered independently: cells belonging to a lineage were selected, reset to their raw CellBender-corrected counts, and re-processed through the same steps at every level: log-normalization, selection of the 3,000 most variable genes within the subset, PCA, per-library Harmony integration, neighbor-graph construction, Leiden clustering at resolution 0.8, and UMAP. The immune compartment yielded myeloid (36,546 cells), T/NK/ILC (31,102), B/plasma (23,974) and granulocyte (4,441) lineages; the non-immune compartment yielded endothelial (23,621), stromal (15,065) and epithelial (6,911) lineages.

T-cell heterogeneity was resolved through a further cascade of subclustering steps within the T/NK/ILC lineage: conventional αβ T cells (21,822 cells) were separated from NK, ILC, γδ T, and proliferating populations, then split into a CD8 arm (6,675 cells) and a CD4 arm (13,409 cells); within the CD4 arm, conventional CD4 αβ cells (5,870 cells) were separated from an innate-like type-17 population (7,539 cells) and annotated separately. This cascade defines the CD4 and CD8 naive, central-memory, effector, tissue-resident-memory, exhausted-effector, regulatory, and Gzmk+ states shown in Fig. 3a-c and Fig. 4a-c.

Cluster identities at every level were assigned de novo from canonical marker evidence, supported by cluster marker genes from Wilcoxon rank-sum tests between clusters.

#### Final curated re-integration and annotation hierarchy

For the final atlas, cells not flagged as low quality based on ambient marker presence were retained. Retained cells were re-integrated from raw counts, re-running normalization, variable-gene selection, PCA, and Harmony integration separately within each compartment as for the subclustering, so that the final embedding reflects only the curated cell set. De novo labels were transferred onto the re-integrated cells and the deep CD4/CD8 T-cell subtypes were promoted into the final labels. The curation step retained 89,938 of 102,290 immune cells (87.9%) and 42,064 of 50,373 non-immune cells (83.5%).

The resulting atlas comprises 132,002 cells (89,938 immune and 42,064 non-immune), organized into a three-level annotation hierarchy used for all downstream figures and composition analyses: 5 coarse lineages, 25 lineages, and 49 fine cell-type states (33 immune, 16 non-immune). The T/NK/ILC compartment of the final atlas, used for the T-cell figures, comprises 30,649 cells.

#### Cell-type identity markers

Identity markers supporting each final label were computed as a one-vs-rest Wilcoxon rank-sum test on log-normalized expression, grouped on the final label column of each subset. Ribosomal and mitochondrial genes were removed before testing, and low-quality labels were excluded both from the tested groups and from the “rest” they were tested against. The top 100 genes per label are reported with log fold change, test score, the fraction of cells expressing the gene within and outside the group, and raw and Benjamini-Hochberg-adjusted p-values. The table is supplied unfiltered by significance so that the full ranking is visible.

#### Compositional analysis

Compositional changes with age and between the intravascular and tissue-resident compartments (Fig. 1e-l, Fig. 2a, Fig. 3c, Fig. 4c and the corresponding Extended Data panels) are reported as the proportion of each annotated cell type derived from each age group, each fraction, and each age × fraction combination, together with the per-animal proportions underlying them. These are descriptive proportions of the sorted, recovered cell population; no significance test is applied to them, and they should not be read as absolute cell numbers per lung. Absolute quantification comes from the flow cytometry reported separately (Fig. 1d, Fig. 3e, Fig. 4e).

#### Pseudobulk differential expression and gene-set enrichment

Differential expression with age was computed at the level of biological replicates rather than cells. Within each cell type, raw CellBender-corrected counts were summed across all cells of that type within an animal to give one pseudobulk profile per animal × cell type; for the immune compartment the IV and TR libraries of an animal were summed into a single per-animal profile, except where the contrast was explicitly by fraction (below). Values were rounded to integers. A pseudobulk profile was required to be built from at least 10 cells; genes with a total pseudobulk count below 10 across the tested samples were dropped; and a cell type was tested only if at least three animals per age group contributed a profile.

Differential expression was fitted with PyDESeq2^13^^,^^14^ using the design ~ age, and the aged versus young contrast was extracted by Wald test with Benjamini-Hochberg control at an adjusted p-value of 0.05. Gene set enrichment analysis was performed with GSEApy^15^^,^^16^ in pre-ranked mode, ranking genes by the DESeq2 Wald statistic against the MSigDB mouse Hallmark collection (mh.all, v2024.1.Mm)^17^, with a minimum gene-set size of 10, a maximum of 500, 1,000 permutations and a fixed random seed. Normalized enrichment scores are reported with FDR q-values; sets at q < 0.25 are treated as enriched. This analysis produces the per-cell-type Hallmark enrichment landscape in Fig. 2b and Extended Data Fig. 4c-d, including the interferon-γ response enrichment in AT2 cells, mesothelial cells, fibroblasts, and lymphatic cells.

The same pseudobulk procedure was applied to the T-cell compartments with the fractions kept apart, giving six groups (all CD8, CD8 IV, CD8 TR, all CD4, CD4 IV, CD4 TR), each contrasted aged versus young (Fig. 3d, Fig. 4d and Extended Data Fig. 6i, 7h). Here the pseudobulk unit is the animal within a fraction, at least two animals per age group were required, and one low-quality CD8 cluster was excluded before aggregation. The CD4 groups were built from the conventional CD4 αβ cells, excluding the innate-like type-17 cluster.

#### Single-cell gene co-expression

Genes co-expressed with an anchor gene within a defined cell population, the analysis underlying the association of Gzmk with Nkg7, Ccl5, and the cytotoxicity/exhaustion markers in Extended Data Fig. 6g-j, were identified from depth-corrected count residuals evaluated at the level of biological replicates rather than of cells.

Detection in droplet data depends strongly on per-cell sequencing depth, so two sparse genes correlate on log-normalized expression simply through shared detection: deep cells detect both, shallow cells detect neither. Rank-based statistics compound this, because the tied zeros share a rank and the coefficient becomes largely a co-zero count. Correlations were therefore computed on analytic Pearson residuals of the raw counts under a depth-only negative-binomial null^18^. For cell *i* and gene *j* the expected count is mu_ij = s_i g_j, where s_i is the cell’s size factor (total counts divided by the population mean) and g_j the gene’s summed counts divided by the summed size factors; the residual is (y_ij - mu_ij) / sqrt(mu_ij + mu_ij^2/theta) with theta = 100, clipped to +/-sqrt(n) cells. Co-detection that depth alone predicts therefore contributes nothing.

Residuals were fitted separately within each animal, which additionally removes the between-animal and age structure that pooling would convert into within-cell correlation. Log total counts, the number of detected genes, and the mitochondrial percentage were then regressed out of both the anchor and the candidate residuals by ordinary least squares, again within each animal, yielding a partial correlation. This adjustment is necessary because a biologically bimodal sparse gene is not Poisson in depth, so its residual retains a depth signal that any gene tracking total RNA content will meet. The ribosomal percentage was deliberately excluded from the nuisance set, since conditioning on it is circular when a ribosomal gene is the candidate.

Candidate genes were required to be detected in at least 10% of cells in the population and in at least three cells in each of at least four animals, giving a pool of roughly 5,500 genes. Within each animal the Pearson correlation between the adjusted anchor and every candidate was computed, transformed to Fisher’s z, and tested across animals with a one-sample t-test (df = k - 1, k being the number of contributing animals); p-values were corrected across the candidate pool by Benjamini-Hochberg^19^. Reported per gene are the across-animal mean correlation (back-transformed from z), its 95% confidence interval, the BH q-value, and the number of animals agreeing in sign. Leading associations were corroborated by a count-level negative-binomial model and by co-detection diagnostics that separate co-occurrence from covariation in magnitude.

Statistical power was gated explicitly rather than applied silently: an animal contributed only if it provided at least 75 cells and at least 10 anchor-positive cells, and a stratum was tested only if at least four animals remained. In the tissue-resident CD8 compartment the young animals contribute 45 to 96 cells each, so 6 of the 8 animals clear the gate there. Two interpretive limits follow. Because candidates are ranked and tested on the same data, the q-values quantify consistency across the contributing animals rather than discovery. And a negative association identifies markers of the cells within the population that do not express the anchor, which is a statement about the composition of cell states, not about transcriptional repression.

#### Ligand-receptor and cell-cell communication analysis

Ligand-receptor interactions (Fig. 2j, 2m-n, Fig. 3l-m, Fig. 4l-m, Extended Data Fig. 5b-c and 5j-k) were inferred with LIANA+^20^ against the mouseconsensus resource (3,989 ligand-receptor pairs).

**Object construction.** Because the CD45− atlas is tissue-resident only, cross-compartment scoring requires pairing each animal’s non-immune cells with its immune cells explicitly. Immune and non-immune cells were concatenated on their shared gene space, with the animal as the unified per-run key so that each mouse’s immune and non-immune cells are co-scored; this is what makes immune to/from non-immune ligand-receptor pairs computable at all. For the fraction-aware analyses each animal’s tissue-resident non-immune cells were paired separately with its IV immune cells and with its TR immune cells, giving sixteen per-animal runs (eight animals × two immune-sender fractions). Library-size normalization (counts per 10,000, log1p) was recomputed on the concatenation, over the full shared gene set, before subsetting to resource genes, so scores are unaffected by the subset.

**Scoring.** LIANA’s rank_aggregate was run independently within each sample, never pooled, with a minimum expression proportion of 0.1, a minimum of 10 cells per cell type, 1,000 permutations of the CellPhoneDB-style specificity test^21^, and a fixed random seed (1337). Running per sample rather than on the pooled object means the animal is the unit of replication throughout, and permits the recurrence criterion below.

**Filtering.** Two filters were applied to the per-sample tables before any aggregation or counting. First, we removed structurally implausible pairs: abundant intracellular proteins listed as ligands (cytoskeletal, chaperone, ribosomal, vesicle-coat, glycolytic, proteasomal, histone, and G-protein/adaptor families), and promiscuous scavenger and endocytic receptors (Lrp1, Lrp2, Rpsa, Scarb1, Scarb2, Msr1, Cd163, Stab1, and Stab2). The first class is removed because these have no secreted form in that role; the second because a promiscuous receptor’s high score carries no information about a specific signaling axis, it only inflates numbers uniformly. Both classes involve pairs that pass a permutation test on abundance alone, so we remove them before, and do not override by, the specificity gate. The second class is a modeling choice rather than a statement of impossibility, since it sets aside genuine secreted-ligand axes such as Apoe-Lrp1 and C3-Lrp1. Both rules were therefore run with and without. The ranking of the leading interactions is unaffected in every variant; only the totals move.

Second, a specificity gate retained only interactions passing the permutation test. Benjamini-Hochberg correction was applied within each sample’s LIANA run. Rows were kept at q ≤ 0.05.

**Reported interaction counts.** Counts of putative interactions were computed on the gated tables before any pathway aggregation, so they do not depend on the signaling taxonomy. In addition to the specificity gate, an interaction was counted only if it was recurrent: the specific directed edge (source cell type, target cell type, ligand complex, receptor complex) had to clear the gate in at least 6 of the 8 animals. Cell types scored in fewer than six animals cannot in principle produce a recurrent edge, so they are excluded from the count heatmaps and named in the figure legend rather than shown as a column of zeros.

**Interaction dot plots.** In the ligand-receptor dot plots, dot size encodes −log10 of the CellPhoneDB permutation p-value on a fixed domain of [0, 3], averaged per animal over every animal in which LIANA returned the pair; color encodes the mean LIANA ligand-receptor score on a fixed shared domain of 0.70-1.0, applied both to filled marks and as a ring color to open ones; and fill encodes reproducibility, with filled marks specific in at least six animals and open marks in fewer. Blanks are informative and distinct: an open mark means the pair was seen in too few animals, a blank cell means the pair was not co-expressed in that cell-type pair, and an absent column means the cell type was not scored in enough animals.

#### Lymphotoxin axis

The lymphotoxin analyses supporting Fig. 6d-f were run on the same gated per-sample LIANA tables and on gene-level expression, and are reported with two modeling decisions made explicit.

**Ligand burden.** A LIANA score is an expression statistic normalized within a cell type and is not weighted by how many cells of that type are present, so it is silent on a mechanism that operates through lymphocyte accumulation. The age question was therefore also posed as a cell-number question. A cell was called LTa1b2-competent if it co-expressed Lta and Ltb, both detected in that same cell, and the LT-competent fraction of the tissue-resident CD45+ compartment was computed per animal. This is a proportion of a sorted population rather than an absolute count per lung, and is reported as such. Young and aged animals were compared with a two-sided Mann-Whitney U test over the eight animals, each animal contributing one value.

#### Secreted-ligand repertoire of the CD45− compartment

The survey of secreted chemoattractants across non-immune cells (Extended Data Fig. 4h) was run over ligands taken from CellChatDB^22^, restricted by role to the ligand column and by category to “Secreted Signaling”, which yields the secreted cytokine, chemokine, and growth-factor repertoire while excluding ECM, cell-contact, and non-protein categories. CellChatDB was accessed through OmniPath^23^, and its human symbols were mapped to mouse through HCOP, deliberately not one-to-one, since one-to-one mapping silently drops mouse paralog pairs such as Ccl21a/Ccl21b. Two additions are recorded per gene in a provenance column: six secreted cytokines that carry no category in the underlying annotation (the IL-12/IL-23/IL-27 shared subunits and Inha), added by name; and four canonical chemokines present in the object but absent from CellChatDB entirely (Cxcl14, Cxcl15, Cxcl17, Il17d). Rows are grouped by CellChatDB pathway, so the displayed classes come from the database. Age-associated changes in this panel are taken from the per-cell-type pseudobulk DESeq2 results described above.
